# Multi-millennial afforestation gradually shapes soil fungal communities

**DOI:** 10.64898/2026.12.15.774281

**Authors:** Romain Darriaut, Baptiste Bertaud, Clément Baracchini, Jonathan Lenoir, Fabien Spicher, Laurie Habermacher, Hélène Horen, Boris Brasseur, Marco Cosme

**Affiliations:** UMR CNRS 7058 «Écologie et Dynamique des Systèmes Anthropisés» (EDYSAN), Université de Picardie Jules Verne, Amiens, France; Université Paris Cité, CNRS, Institut de Physique du Globe de Paris, Paris F-75005, France

## Abstract

Soil fungal communities are key drivers of forest biogeochemical processes, ecological interactions and ecosystem services. Yet, our understanding of how they change over the course of thousands of years after afforestation is limited. Here, we used ITS metabarcoding to characterise soil fungal communities across an afforestation chronosequence, determined through historical land-use reconstruction, spanning from 22- to approximately 10000-year-old forests in France and Belgium, along with soil pH. We assigned ecological guilds and edibility to observed fungi and established co-occurrence networks. Soil pH decreased strongly with forest age. Community composition turned over continuously along the gradient, while richness declined weakly and Shannon diversity did not change significantly. Although guild-level composition remained mostly stable, we observed shifts in specific ecological interactions. Plant-pathogen representation declined with increasing forest age, and ectomycorrhizal exploration types shifted towards contact types, largely reflecting a gradual increase of *Russula* taxa, which predominated in ancient forests. Despite substantial taxonomic turnover, genus-level co-occurrence networks of recent and ancient forests showed similar topology and resistance to simulated node removal. The long-term forest decline in plant pathogens was robust across annotation databases, while shift in exploration-type was largely attributable to a single dominant genus. When mapped onto an independent edibility classification, the same *Russula* dominance accounted for the increase in edible mushrooms in ancient, more acidic forests. Overall, our study offers new insights into the long-term forest impacts on soil fungal diversity, functions, and potential services over a multi-civilizational timescale.

## Introduction

Soil fungi mediate organic-matter decomposition, nutrient cycling and carbon sequestration, and establish beneficial and pathogenic interactions with plants, including mycorrhiza associations that form symbioses with the vast majority of land plants (van der Heijden *et al*. 2015). Global analyses estimate that arbuscular mycorrhizal (AM) fungi alone maintain approximately 1.10 × 10^17^ km of living hyphae in topsoils, accumulating each year roughly one billion metric tons of carbon (Stewart *et al*. 2026), while ectomycorrhizal (ECM) fungi receive larger share of plant photosynthates, particularly from tree roots in forests, with recent estimates at around 9.07 Gt CO_2_e yr^-1^ (Hawkins *et al*. 2023). Globally, terrestrial ecosystems dominated by ECM plant-fungus interactions, typically forests, tend to stock higher amounts of carbon in soils, depending on biome (Soudzilovskaia *et al*. 2019). Forests cover nearly one-third of the global land surface and sustain much of terrestrial biodiversity while playing a central role in human well-being and climate regulation (FAO 2025), with the latter increasingly recognized to be dependent on forest age, although evidence remains limited to centennial timescales (Besnard *et al*. 2025, Markuljaková *et al*. 2026).

Within forest soils, the extraradical ECM mycelium alone can account for roughly one-third of microbial biomass and, together with associated roots, half of the dissolved organic carbon (Högberg and Högberg 2002). Beyond their direct contribution to biomass and carbon fluxes, interactions among fungal guilds further shape soil ecological dynamics. Competition between ectomycorrhizal and free-living saprotrophic fungi for organic nutrients, the so-called Gadgil effect, has long been proposed to slow decomposition, although both its magnitude and its direction prove highly contingent on environmental context (Fernandez and Kennedy 2016). Many fungal lineages occupy a continuum between saprotrophy and symbiosis rather than discrete ecological categories, with repeated evolutionary transitions and frequent retention of residual saprotrophic capacities in ECM taxa (Martin and Tan 2025).

Edaphic conditions strongly shape soil microbial communities, with bacterial assemblages responding sharply to pH gradients, and the same factor also acts as a major filter for fungal communities particularly after accounting for vegetation (Rousk *et al*. 2010, Labouyrie *et al*. 2023). Soils tend to acidify under humid climates, where precipitation exceeds evapotranspiration (Slessarev *et al*. 2016). Under such climates, afforestation itself commonly drives acidification, as shown by a recent meta-analysis, reporting an average pH decline of 0.07 units from non-afforested to afforested paired plots, with stronger effects under ECM-associated conifers (Yuan *et al*. 2023). In loessic soils of central Belgium, Bossuyt *et al*. (1999) identified legacies of past human influence in afforested soils in terms of both pH and ‘naturalness index’, with the latter aggregating eluviated and illuviated horizon characteristics as well as organic-layer thickness. A deep soil-profile study in North-France also showed legacy effects on soil pH more than a millennium after afforestation, with a gradual acidification particularly evident at the topsoil (Brasseur *et al*. 2018).

Forest chronosequences provide a valuable framework for revealing the long-term impacts of afforestation on terrestrial ecosystems and for tracking how ancient legacies are reflected in soil chemistry and microbial taxonomic and functional turnover, in particular when trajectories exceed the life span of researchers (Walker *et al*. 2010). They also offer a glimpse into potential long-term trajectories of current afforestation efforts. However, most chronosequence studies so far have largely focused on soil pH (Brasseur *et al*. 2018) or on climate-regulating functions over centennial timescales (Besnard *et al*. 2025, Markuljaková *et al*. 2026), while studies of fungal communities in soils have considered mainly stand or vegetation age, or decadal successional stages, rather than considering forest continuity itself across successive stands (Tedersoo *et al*. 2014, Radujković *et al*. 2020, Guo *et al*. 2025, Panico *et al*. 2025, Zhao *et al*. 2025, Lindahl *et al*. 2026). Nevertheless, these studies have greatly advanced our understanding of temporal dynamics in soil fungal communities, establishing landuse history as an important factor shaping their composition. For instance, a large-scale global survey of soil fungi revealed that vegetation age is a relatively stronger predictor of AM fungal community richness compared with climatic potential evapotranspiration, soil pH, among other factors (Tedersoo *et al*. 2014), while a meta-analysis of exploration types in ECM fungi showed that short-distance types decreased and medium- to long-distance types increased with stand age up to around 200 years (Guo *et al*. 2025). Increasing stand age up to 200 years in Swedish boreal forests also revealed an increasing ECM fungal richness peaking at around 40 years, while ECM community composition appeared to stabilise at around 100 years (Lindahl *et al*. 2026). Afforestation of temperate mountain grasslands in Italy over the last 70 years resulted in a progressive reduction in α-diversity of soil fungal communities, while promoting the relative abundance of ECM *Basidiomycota* (Panico *et al*. 2025). Succession in temperate forests in China showed increased α-diversity of ECM fungal communities colonising Pinaceae roots, with genera dominance shifting from *Amphinema* and *Suillus* to *Piloderma*, *Russula*, *Sebacina*, and *Tomentella* over time, while the interconnectivity among ECM fungal co-occurrence became greater in older trees (Zhao *et al*. 2025). Changes in fungal communities can also occur over shorter timescales, as observed in other functional groups such as saprotrophs, whose community composition can undergo a succession across wood-decay stages, from recently fallen wood up to 6 years of decomposition (Fukasawa 2021). Overall, fungal diversity in forest soils can itself peak at intermediate stages of succession before stabilising, or even starting to decline, which often occurs under the effects of gradual acidification and trophic specialisation (Panico *et al*. 2025, Lindahl *et al*. 2026).

Most recent forest chronosequence studies span only a few decades to a couple of centuries, and their interpretation as temporal trajectories requires careful consideration of the space-for-time substitution (Walker *et al*. 2010, Zhao *et al*. 2025). They rely on the assumption that stands of different ages share comparable environmental and historical conditions and represent stages along the same successional trajectory, rather than differences arising from site-specific trajectories (Walker *et al*. 2010). This assumption becomes even more difficult to evaluate over extremely long timescales that extend beyond documented land-use histories, despite its importance to resolve how trajectories of fungal community diversity, guild composition, and inferred ecological interactions develop as a result of ancestral legacies after thousands of years of land occupation. One way to overcome this limitation is to combine chronosequences with homogeneous parent material and geohistorical reconstruction, using historical, archaeological, geomorphological and soil evidence together to reconstruct land-use histories that allow us to identify patterns and trajectories over millennial timescales (Brasseur *et al*. 2018). Whether the patterns observed over these timescales persist over millennia remains poorly resolved. It is therefore unclear whether changes in fungal diversity, guild composition, and inferred associations continue in the same direction over millennial timescales. These patterns can be investigated using high-throughput sequencing of the ITS region that resolves soil fungal communities down to rare and previously unculturable taxa (Nilsson *et al*. 2019), allowing us to identify whether certain fungi may be particularly inherited only after long-term forest successions. This, combined with functional annotation tools that assign sequences to ecological guilds, can allow us to directly link these patterns to long-term preservation of fungal ecological roles.

Here, we used a multi-millennial afforestation chronosequence spanning 22- to 10000-year-old forests in France and Belgium to examine how the coupled gradient of forest age, and tightly associated soil pH, restructures soil fungal community composition, functional traits, and co-occurrence networks towards extremely ancient forest histories. In particular, we wanted to know whether older, often more acidic stands (i) decline in fungal diversity, (ii) shift towards acid-tolerant *Basidiomycota* and ECM fungi, (iii) promote ECM exploration types towards longer-distance foraging, and (iv) restructure their fungal co-occurrence networks.

## Material and Methods

### Study site and sampling design

The study area is located on loess-derived Luvisols in northern France and Belgium. The local plateau lies at an elevation of approximately 100–180 m a.s.l. The climate is humid temperate, with a mean annual air temperature of approximately 9°C, annual precipitation ranging from 700 to 850 mm, and a Turc potential evapotranspiration (PET) of 570 to 600 mm (SILVAE portal, AgroParisTech-INRA & LERFoB). Forest stands are dominated by European beech (*Fagus sylvatica*), oak (*Quercus robur*), and European hornbeam (*Carpinus betulus*). All stands are over 80 years old, except for those in recently afforested parcels. All study parcels are located on plateau areas with very gentle slopes (<5%) to minimise the effects of soil erosion and topography-related spatial heterogeneity in acid-neutralising capacity. The soils have developed on thick periglacial loamy deposits belonging to the Western European loess belt, which constitute a relatively homogeneous parent material across northern France (Antoine *et al*. 2003).

The study used a multi-millennial afforestation chronosequence sampled in March 2021 across the Hauts-de-France region (northern France) and Belgium, comprising forest stands of eight afforestation ages (22, 85, 150, 200, 600, 1600, 2100, and 10000 years ; **Figure 1a**). Their land-use history was reconstructed from old aerial photographs, historical maps & archival records, archaeological data, ^14^C dating, soil characteristics and microtopographical patterns on digital elevation model (DEM) built on aerial Lidar data (IGN -RGE ALTI® 2.0, 1 m) (**Supplementary Table 1**). Each parcel is identified by a site code combining its afforestation age and, when several parcels share the same age, an abbreviation of its location (e.g. F600BC). A total of fifteen wooded parcels were each sampled at six plots, and one adjacent non-afforested agricultural field (three plots, taken as the age-0 reference). At each of the 93 sampled plots, three samples totaling 50g were taken using a sterile tube placed in the freezer at -20°C before the end of the day. These samples were systematically collected from the organo-mineral A horizon (∼5 cm depth, beneath the litter layer) of Luvisols on plateau silts.

**Figure 1.**
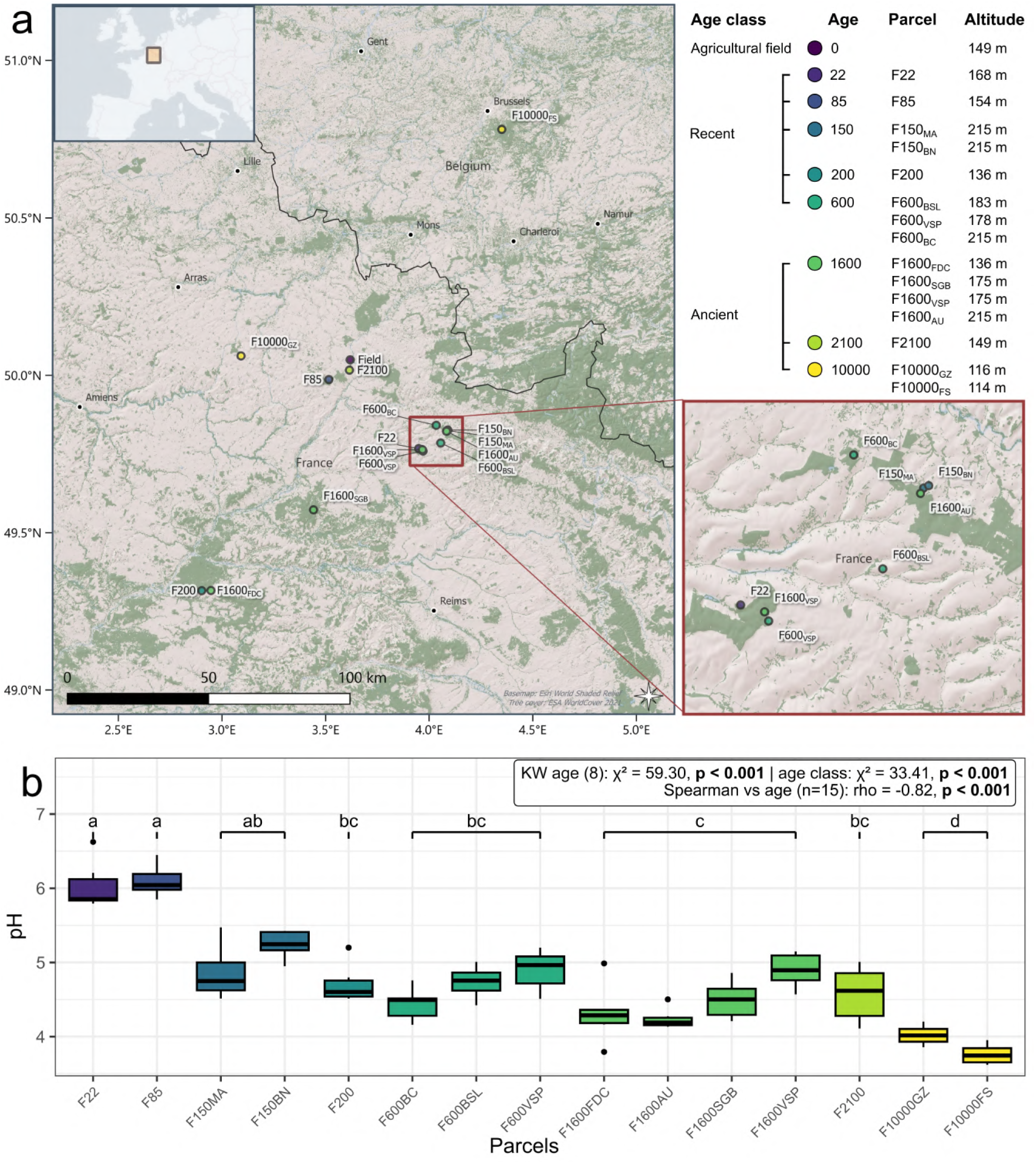
Multi-millennial afforestation chronosequence and its coupled age-pH gradient. (**a**) Location of the 15 forest parcels and the agricultural reference field in France and Belgium. Points are coloured by afforestation age, with site altitude given in the key. ( **b**) Soil pH per parcel. Kruskal-Wallis tests across age modalities and age classes, and Spearman correlations with afforestation age, are reported.

On previously collected, air-dried and sieved (<2mm) soil samples (same depth), we measured pH in distilled water (ISO 10390:2004) using two glass electrodes.

### DNA extraction, amplification and sequencing

DNA was extracted from 250 mg of lyophilized and ground soil using the DNeasy PowerSoil Pro kit (QIAGEN) following the manufacturer’s protocol. The fungal ITS1 region was amplified with primers ITS1F (5’-CTT GGT CAT TTA GAG GAA GTA A-3’ ; Gardes and Bruns 1993) and ITS2 (5’-GCT GCG TTC TTC ATC GAT GC-3’ ; White *et al*. 1990), following the modifications of Smith and Peay (2014), with Illumina Nextera adaptors (forward overhang 5′-TCG TCG GCA GCG TCA GAT GTG TATA AGA GAC AG-3′; reverse overhang 5′-GTC TCG TGG GCT CGG AGA TGT GTA TAA GAG ACA G-3′), using the Phusion High-Fidelity PCR kit (New England Biolabs). Each 25 µl indexing PCR reaction contained 5 µl of GC buffer, 0.5 µl of dNTPs (2.5 mM), 0.5 µl of each primer (10 µM), 3µl of BSA (New England Biolabs ; 0.8 mg/mL, pH 7.0, 20 mM KPO4, 50 mM NaCl, 0.1 mM EDTA, and 5% Glycerol), 0.2 µl of DNA polymerase, 3 µl of DNA template, and 12.3 µl of nuclease-free water. Cycling conditions were 98°C for 1 min, followed by 35 cycles of 98°C for 30 s, 55°C for 30 s and 72°C for 30 s, with a final extension at 72°C for 10 min. The second (indexing) PCR used 25 µl reactions of 5 µl High-Fidelity buffer, 0.5 µl dNTPs (2.5 mM), 5 µl of an i5/i7 index primer pair (5 µM), 0.2 µl DNA polymerase, 2 µl of four-fold diluted first-PCR product, and 12.3 µl nuclease-free water, cycled at 98°C for 1 min, 11 cycles of 98°C for 10 s, 63°C for 30 s and 72°C for 30 s, with a final extension at 72°C for 10 min. PCR products were checked by 1.2 % agarose gel electrophoresis. Successful amplicons were pooled by gel band intensity, normalized in ImageJ, and purified from primers and primer dimers by 1% agarose gel electrophoresis followed by gel excision and extraction (QIAquick Gel Extraction Kit, QIAGEN). Mean amplicon length of pooled libraries was determined on an Agilent 2100 Bioanalyzer, and library concentration was quantified on a Qubit 4 fluorometer (Broad Range dsDNA kit, Thermo Fisher Scientific). Negative controls were included throughout library preparation and sequencing to monitor contamination. Libraries were sequenced on an Illumina NextSeq 2000 (P1 XLEAP reagent kit, 600 cycles), paired-end, for a total of 200 million reads.

### Amplicon sequence processing and taxonomy assignment

Raw ITS1 reads were processed with DADA2 (Callahan *et al*. 2016). Reads containing ambiguous bases were removed (maxN = 0) using filterAndTrim, after which forward and reverse primers, including their reverse-complement occurrences resulting from read-through of short ITS amplicons, were removed using cutadapt. Reads without the expected primer sequences were also removed. Resulting reads shorter than 50 bp were also excluded before quality filtering. Forward and reverse reads were then quality-filtered using filterAndTrim, allowing a maximum of two and three expected errors, respectively (maxEE = c(2, 3)), truncating reads at the first quality score ≤ 2 (truncQ = 2), removing reads shorter than 120 bp (minLen = 120), and removing reads matching the PhiX genome (rm.phix = TRUE). Reads were not truncated to a fixed length to preserve the natural length variation of the ITS1 region. Error rates were learned independently for forward and reverse reads using learnErrors, and ASVs were subsequently inferred using the DADA2 denoising algorithm. Forward and reverse denoised reads were merged using mergePairs and used to construct the ASV sequence table. Chimeric sequences were identified and removed de novo using the consensus method implemented in removeBimeraDenovo. Finally, merged ASVs outside the 130-420 bp length range were removed, retaining a total of 18,223 ASVs.

Taxonomy was assigned against the UNITE database (v. 29.11.2022; Abarenkov *et al*. 2024), of which 17,826 were classified as Fungi and kept for subsequent analyses. Three forest plots (I5, J2, K2) were excluded, leaving 90 samples (87 forest plots, 3 field plots) for analysis. Sample-based rarefaction curves (**Figure S1**) approached a plateau for all samples at their native sequencing depth (71,885 to 588,874 reads, median 211,292); no rarefaction was applied. Instead, counts were converted to relative abundances and Hellinger-transformed (Legendre and Gallagher 2001) for community-level ordination and permutation-based tests. Diversity indices, differential-abundance testing and network inference used the raw or method-specific normalizations described in their respective sections.

### Functional guild and trait assignment

Functional guilds were assigned at genus level from the FungalTraits database (Põlme *et al*. 2020), using each genus’s primary lifestyle. Three focal guilds were retained for the community analyses: ectomycorrhizal fungi (ECM), plant pathogens, and saprotrophs (all saprotroph lifestyles pooled), while the remaining lifestyles (ericoid and arbuscular mycorrhizae, endophytes and others) were tracked separately, and genera without a genus-level assignment were left unassigned. Finer functional traits, including ectomycorrhizal exploration type and decay substrate, were taken from the same FungalTraits table. Assigned taxa accounted for 70.7% of reads and 39.8% of ASVs. Most unassigned ASVs (47% of the total) lacked a genus-level assignment and could not be classified by any trait database. FUNGuild (Nguyen *et al*. 2016) using FUNGuildR (v0.3.0; confidence “Probable” or higher) was retained as a supplementary cross-check, as guild assignments can differ between the two databases (Tanunchai *et al*. 2023).

### Statistical analyses

All analyses were performed on R (v4.6.1) with RStudio (2026.06.0). Confirmatory tests of the age effect were run at the site level (*n* = 15 parcels; per-sample relative abundances averaged to parcel centroids before Hellinger transformation). Exploratory, within-site analyses were run at the plot level (*n* = 87 without the field, *n* = 90 with field), with parcel as a stratifying factor in permutation tests using *how* function from the “permute” package (v0.9-10; blocks = parcel) or as a random intercept in mixed models. Afforestation age was analysed as a continuous predictor, log_10_-transformed to reflect the gradient design, and as a two-level factor for comparison (Recent, ≤ 600 yr, *n* = 8 parcels; Ancient, ≥ 1600 yr, *n* = 7 parcels). Because the oldest ages are historical and archaeological estimates, community composition was also tested against the rank of afforestation age.

Community composition was ordinated by non-metric multidimensional scaling (NMDS) using *metaMDS* function from “vegan” package (v2.7-5), and tested by permutational multivariate analysis of variance using *adonis2* (PERMANOVA, 999 permutations) on Hellinger/Euclidean distances, with multivariate dispersion assessed using *betadisper*. The independent and shared contributions of afforestation age and soil pH to compositional variance were quantified by variation partitioning using *varpart* at the site level. Observed richness and Shannon diversity were computed on raw counts because sequencing depth did not confound richness, neither differing between age classes (Kruskal-Wallis, p = 1.00) nor correlating with afforestation age (Spearman *ρ* = 0.20, *p* = 0.47), and rarefaction was avoided as it discards data and inflates variance (McMurdie and Holmes 2014). Differences across the eight age modalities were assessed by Kruskal-Wallis tests with Dunn post-hoc comparisons (Benjamini-Hochberg-corrected) using “multcompView” (v0.1-12) and *dunnTest* from “FSA” (v0.10.1).

Univariate responses (guild and trait relative abundances, diversity indices) were related to soil pH by Spearman rank correlation at the site level, and to afforestation age by linear mixed models with parcel as a random effect using lmer from “lmerTest” (v3.2-1). For α-diversity, age was log10-transformed and significance assessed with Kenward-Roger degrees of freedom using “pbkrtest” (v0.5.5), complemented by a linear regression on parcel means (n = 15). Spatial autocorrelation was tested by Mantel tests (Spearman, 999 permutations) relating geographic distance to community distance and to pairwise pH difference using *mantel* from “vegan”, and the contribution of space was assessed by variation partitioning of composition among afforestation age, soil pH and distance-based spatial predictors. Site elevation was extracted from a digital elevation model with *get_elev_point* from “elevatr” (v0.99.1), and related to afforestation age and pH by Spearman correlation.

Differential abundance across afforestation age was explored at genus and functional-guild level using Linear Discriminant Analysis Effect Size (LEfSe) (Segata *et al*. 2011) from “lefser” (v1.22.0; KW with p < 0.05; LDA effect size ≥ 2.0), and applied to the binary contrast of ancient or recent forests, as no biomarker passed this threshold when comparing all the age-parcel conditions.

### Co-occurrence network analysis

Genus-level co-occurrence networks were inferred separately for recent and ancient forests using the neighbourhood-selection (MB) method implemented in SpiecEasi (v1.99.0; Kurtz *et al*. 2015), with StARS model selection (lambda.min.ratio = 0.05, nlambda = 50, 200 subsampling replicates). Genus-level networks used the 312 genera present in at least 20% of forest samples, with the Recent group (45 plots) subsampled to 42 to match the ancient group for comparability of raw network metrics. Edge sign was recovered from the estimated inverse-covariance structure using “symBeta” function, and nodes were annotated with their FungalTraits guild for display. Modularity was assessed by Louvain community detection using *cluster_louvain* from “igraph” (v2.3.3), and network structure was summarised by the number of nodes and edges, density, mean degree and modularity (Q). Candidate keystone taxa were classified from within-module connectivity (Zi) and among-module participation (Pi) following Guimerà and Amaral (2005), with the standard thresholds Zi = 2.5 and Pi = 0.62. Network robustness was quantified as the decline of the largest connected component under targeted (hub-first) versus random node removal.

The recent and ancient networks were compared at three distinct levels. Between-group differences in global metrics (density, mean degree, modularity, degree centralization and the proportion of positive edges) were tested by a label-shuffling permutation test: the class labels were permuted across the 84 plots, both networks refitted, and each observed difference compared to the null of 100 permutations. Uncertainty on each metric was estimated separately by bootstrapping plots within each class (100 resamples with replacement, refitting each time) to give 95% confidence intervals. The reproducibility of individual associations was summarised as the percentage of each network’s edges recovered in at least 50, 70 and 90% of bootstrap resamples. The permutation test provides the formal comparison, the confidence intervals describe metric uncertainty, and the edge-recovery frequencies describe association stability.

### Mushroom edibility annotation

Species-level assignments in our dataset were cross-referenced against the most recently reviewed global classification of 2,786 edible wild mushroom-forming fungi, which assigns species to five categories (confirmed edible, edible under conditions, edibility uncertain, poisonous, or unconfirmed), based on 9,783 documented case reports (Li *et al*. 2021). Binomials from the UNITE assignment were matched to the reference by exact name after normalisation of authorities and infraspecific tags. Reads assigned to species reported as edible or conditionally edible were related to soil pH by Spearman correlation at the site level. Their concentration within the dominant genus *Russula* was assessed by recomputing the association after removing *Russula*. Observed richness and Shannon diversity of the edible mushroom-forming species were also estimated using the “vegan” R package.

## Results

### A coupled forest age-acidification gradient

At the site level, pH was strongly and negatively correlated with afforestation age (log10-transformed; *r* = -0.89, *p* < 0.001, *n* = 15), with an averaged pH of 5.13 ± 0.62 in recent stands (22 to 600 years) and 4.33 ± 0.37 in ancient stands (1600 to 10000 years) (**Figure 1b**). Most of the variation in pH occurred among parcels rather than within them (87.7% of the total variance), and afforestation age and soil pH were therefore strongly coupled in the chronosequence and could not be statistically separated.

The age-pH gradient was not strongly aligned with geographic distance. At the site level (*n* = 15), fungal community composition was weakly correlated with geographic distance (Mantel, Spearman, 999 permutations: *r* = 0.36, *p* = 0.045), an effect driven largely by the single most distant parcel, whereas the driver of the gradient soil pH was spatially unstructured (*r* = 0.10, *p* = 0.23). Variation partitioning that included a spatial component attributed only a small, non-dominant fraction to space alone (adjusted *R*^2^ = 0.07), comparable to pH alone (≈ 0.06) and leaving most variation unexplained (residual = 0.88). Site elevation (114-215 m) was unrelated to afforestation age (Spearman *ρ* = -0.45, *p* = 0.095) or to pH (*ρ* = 0.32, *p* = 0.25).

### Fungal community composition turns over continuously, with a weak decline in diversity

The mycobiota was dominated throughout by *Basidiomycota* (51.9 %) and *Ascomycota* (25.5 %), with *Mortierellomycota* (10.5 %) and a minor fraction of *Rozellomycota* (4.5 %) and *Chytridiomycota* (0.2 %), and unassigned phyla (6.6 %) (**Figure 2a**). The sharpest phylum-level contrast occurred between the agricultural field and the forest stands rather than along the chronosequence: the agricultural field was *Ascomycota*-dominated (49.5%) with far fewer *Basidiomycota* (16.7%), whereas across forest stands, *Basidiomycota* and *Ascomycota* were essentially stable with age (change ≤ 1.5 % between recent and ancient stands). A core of 484 ASVs was shared among the agricultural field and the recent and ancient forest soils (**Figure S2a**), but most ASVs were age group-specific, and only 195 ASVs were common to all eight age groups (**Figure S2b**).

**Figure 2.**
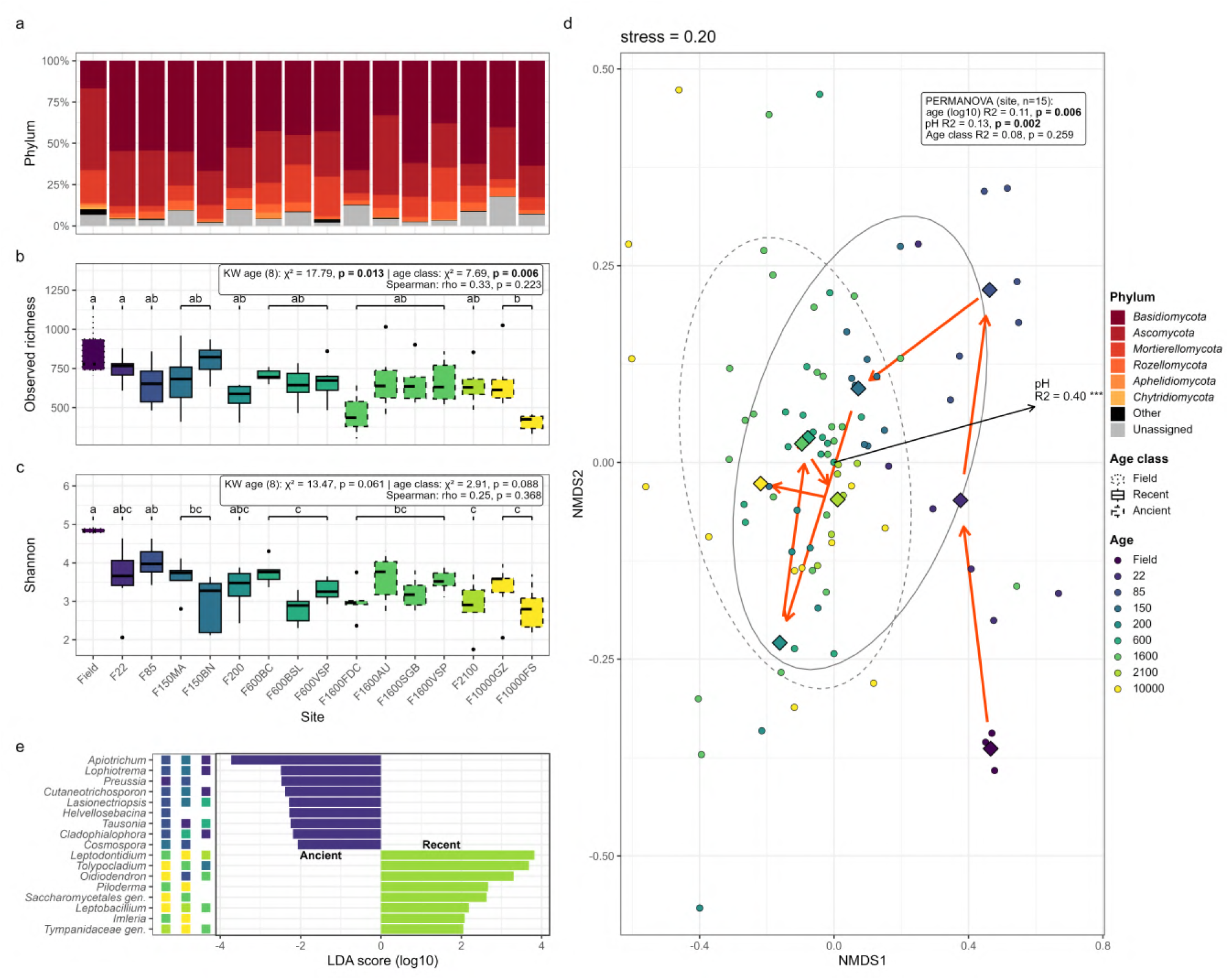
Soil fungal community composition and diversity along the afforestation chronosequence. Samples are grouped by parcel (15 forest parcels × 6 plots + agricultural field, *n* = 3). (**a**) Mean relative abundance of the seven most abundant fungal phyla per parcel. Rarer phyla and unassigned reads are pooled as ‘Other’ and ‘Unassigned’, respectively. The (**b**) observed ASV richness and (**c**) Shannon diversity per plot are shown. Boxes are filled by afforestation age and outlined by age class (field = dotted; recent ≤ 600 years = solid; ancient ≥ 1 600 years = dashed). Letters indicate pairwise differences among age modalities (Dunn’s test with Benjamini-Hochberg correction) and are descriptive only; the formal test of the age effect (linear mixed model with parcel as random effect) is given in **Table 1**. (**d**) Unconstrained NMDS of plot-level communities (Hellinger-transformed abundances, Euclidean distance; stress = 0.20) are shown. Points are coloured by afforestation age and 1-SD ellipses are shown. Dark orange arrows connect successive age-modality centroids. The black vector is soil pH fitted by envfit (*R*^2^ = 0.40, *p* = 0.001; agricultural field samples excluded). (**e**) Genus-level biomarkers separating recent from ancient forests (LEfSe; Kruskal-Wallis *p* < 0.05, LDA ≥ 2.0). Bars show the 17 discriminant genera, while coloured squares indicate the age modalities of highest abundance.

**Table 1.** Multivariate and univariate tests of the soil fungal community along the afforestation gradient. Composition and dispersion use Hellinger distance and 999 permutations. α-diversity uses a linear mixed model with parcel as a random effect (log10 afforestation age). pseudo-*F* = PERMANOVA (adonis2); *F* = betadisper (permutest; *R*^2^ undefined); *t* = LMM fixed-effect slope on log10(age) (lmerTest, Kenward-Roger df).

| Response | Predictor | Level (n) | df | Statistic | Stat. type | *R*<sup>2</sup> | *p* |
|---|---|---|---|---|---|---|---|
| Composition | Soil pH | Site (15) | 1 | 1.91 | pseudo-*F* | 0.128 | **0.002** |
| Composition | log<sub>10</sub>(age) | Site (15) | 1 | 1.66 | pseudo-*F* | 0.113 | **0.006** |
| Composition | Age class | Site (15) | 1 | 1.10 | pseudo-*F* | 0.078 | 0.259 |
| Composition | Soil pH (in parcel) | Plot (87) | 1 | 3.42 | pseudo-*F* | 0.039 | 0.642 |
| Dispersion | Age class | Plot (87) | 1 | 0.004 | *F* | — | 0.955 |
| Dispersion | Afforestation age | Plot (87) | 7 | 4.82 | *F* | — | **0.002** |
| Richness | log10(afforestation age) | Plot (87), LMM | 12.8 | -2.17 | *t* | — | 0.049 |
| Shannon | log10(afforestation age) | Plot (87), LMM | 12.8 | -1.88 | *t* | — | 0.084 |

Observed ASV richness varied significantly among age groups (Kruskal-Wallis *χ*² = 17.79, *p* = 0.013; **Figure 2b**) and Shannon diversity marginally (*χ*² = 13.47, *p* = 0.061; **Figure 2c**). Both indices tended to decrease with afforestation age. In linear mixed models accounting for the nesting of plots within parcels, richness decreased by 70 ASVs per tenfold increase in age ( *p* = 0.049), and similarly at the parcel level (*p* = 0.047), whereas the decrease in Shannon diversity was not significant ( *p* = 0.084; **Table 1**). Neither index was correlated with soil pH (Spearman: Observed richness *ρ* = 0.33, *p* = 0.223; Shannon *ρ* = 0.25, *p* = 0.368), in contrast to community composition.

In contrast to α-diversity, unconstrained ordination recovered a continuous compositional turnover: successive age centroids (one centroid per parcel, *n* = 15) traced a directional trajectory in NMDS space (NMDS stress = 0.20; **Figure 2d**), along which soil pH was a strong correlated fit (envfit *R*^2^ = 0.40, p = 0.001). At the site level, community composition varied with soil pH (PERMANOVA: *R*^2^ = 0.128, *p* = 0.002) and with log_10_(age) (*R*^2^ = 0.113, *p* = 0.006), and this held when age was coded as ranks (R² = 0.109, p = 0.008), whereas the binary recent versus ancient age class explained little and was not significant (*R*^2^ = 0.078, *p* = 0.259).

Community dispersion differed among the eight age groups (betadisper: *p* = 0.001) but not between the binary recent and ancient ages (*p* = 0.955), suggesting that variation in within-class heterogeneity is not captured by the binary age contrast. Age could not be tested at the plot level under parcel-stratified permutation because it is invariant within a parcel, whereas soil pH, which varies within parcels, showed no within-parcel effect (*p* = 0.642). Variance partitioning attributed 4.1% of compositional variation to pH alone, 2.0% to the shared age-pH fraction and none to age alone, consistent with the strong collinearity between the two predictors.

Genus-level differential abundance within the forest (LEfSe; Kruskal-Wallis *p* < 0.05; LDA ≥ 2.0) separated recent from ancient stands: 17 genera were identified, 9 of recent and 8 of ancient soils ( **Figure 2e**). Ancient soils were enriched in mycorrhizal and root-associated fungi: the ectomycorrhizal *Piloderma* and *Imleria*, the ericoid *Oidiodendron* and the dark-septate *Leptodontidium*, whereas recent forest were more enriched with yeasts and saprotrophs such as *Apiotrichum*, *Cutaneotrichosporon*, *Tausonia*, *Preussia*, *Cosmospora*. When the agricultural field was included, 69 genera passed the Kruskal-Wallis screen but the discriminant step could not be fitted as the field is represented by a single site, leaving no within-class variance.

### Functional guilds hold steady while ectomycorrhizal foraging and wood decay shift

Broad fungal guild composition remained relatively stable, despite changes in specific functional groups and traits. Recent and ancient communities overlapped in the functional ordination, with the agricultural field set apart (**Figure 3a**), and guild composition did not vary at the site level against age class (PERMANOVA: *R*^2^ = 0.11, *p* = 0.21), age(log_10_) (*R*^2^ = 0.15, *p* = 0.12), and pH (*R*^2^ = 0.13, *p* = 0.13). The guilds driving the 84.7% of variance captured by the PCA were the ECM fungi, animal parasites, plant pathogens and saprotrophs (wood, dung, soil, litter, unspecified), whereas the remaining guilds (AM, ericoid and orchid mycorrhizae, foliar and root endophytes, epiphytes, lichenized fungi, lichen, algal and mycoparasites, and others) clustered near the centre of the ordination.

**Figure 3.**
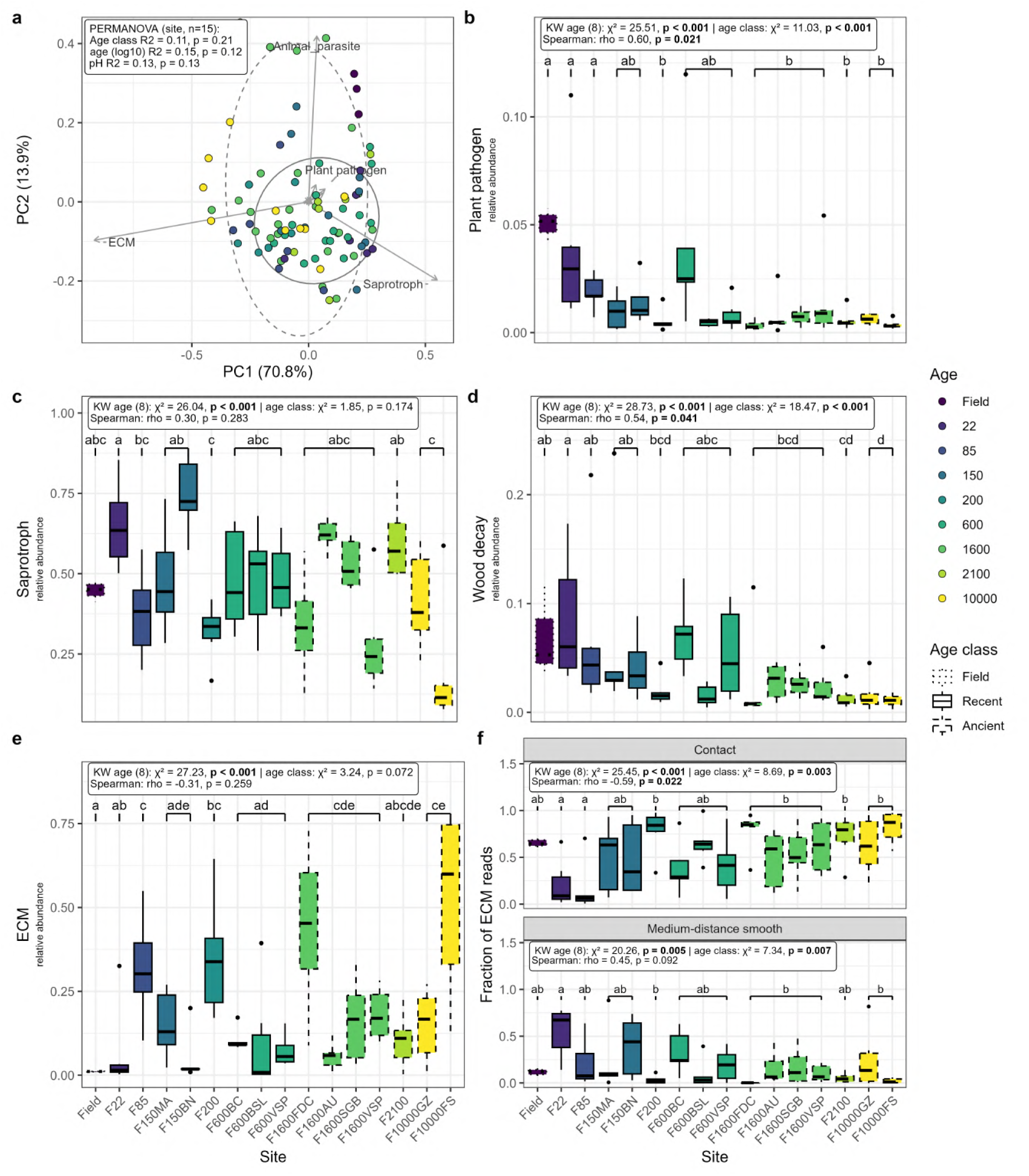
Guild-level functional response of the soil fungal community to the afforestation gradient assigned with FungalTraits. (**a**) Hellinger-based PCA of functional-guild composition. Points are samples coloured by afforestation age, with agricultural field samples are shown as diamonds. Grey ellipses represent 68 % normal ellipses for the Recent and Ancient age forest classes, black arrows show guild loadings, and soil pH was fitted post hoc (envfit). The inset reports the site-level PERMANOVA (*n* = 15 forest parcels). Community-wide relative abundance of (**b**) plant pathogens, (**c**) saprotrophs, (**d**) wood decayers and (**e**) ectomycorrhizal (ECM) fungi; each box represents one parcel (six plots; Field = agricultural baseline, *n* = 3). (**f**) Within-ECM fraction of contact and medium-distance smooth exploration types. Letters indicate pairwise differences among forest age modalities (Dunn test with Benjamini-Hochberg correction). Insets give Kruskal-Wallis tests across age modalities and Spearman correlations with soil pH at the site level (*n* = 15; agricultural field excluded).

Plant-pathogen reads changed across afforestation age (Kruskal-Wallis: *χ*^2^ = 25.51, *p* = 0.001) which were about twice as frequent in recent as in ancient stands (1.8% vs 0.7%), and increased with pH (Spearman *ρ* = 0.60, *p* = 0.021; **Figure 3b**). Saprotrophs, the dominant guild, ranged from 42.5% of reads in ancient stands to 50.2% in recent ones, without a monotonic pH trend (*ρ* = 0.30, *p* = 0.28; **Figure 3c**). Among the finer traits that shifted along the gradient, the share of wood decayers fell as soil acidified (*ρ* = 0.54, *p* = 0.041) and differed among afforestation age classes (Kruskal-Wallis: *χ*^2^ = 28.73, *p* < 0.001) and between ancient and recent stands (Kruskal-Wallis: *χ*^2^ = 18.47, *p* < 0.001; **Figure 3d**). This decline did not depend on one or two dominant genera: no single wood-decay genus exceeded 17% of wood-decay reads, and the correlation persisted when the most abundant genera *Chloridium* and *Calocera* were removed (*ρ* = 0.62, *p* = 0.016).

ECM fungi showed no monotonic association with pH (*ρ* = -0.31, *p* = 0.26; **Figure 3e**), although their abundance differed among age modalities (KW *χ*^2^ = 27.23, *p* < 0.001). Within the ECM fungal community, contact exploration types increased as pH fell (*ρ* = -0.59, *p* = 0.022) while medium-distance smooth types declined (*ρ* = 0.45, *p* = 0.092), and the exploration-type composition as a whole tracked pH (PERMANOVA *R*^2^ = 0.29, *p* = 0.006) and age (*R*^2^ = 0.23, *p* = 0.016; **Figure 3f**). Unlike the saprotrophic guild, this community-level shift was driven by *Russula*, which alone accounted for 58% of ECM reads, and the association with soil pH disappeared once it was excluded (contact: *ρ* = -0.05, *p* = 0.87; exploration-type composition: *R*^2^ = 0.09, *p* = 0.32). Animal-parasite abundance did not vary along the gradient and is not shown.

Within each guild, a few genera dominated (**Figure S3**). As mentioned previously, ectomycorrhizal reads were overwhelmingly *Russula* (46% recent, 68% ancient forests of ECM reads), with *Inocybe*, *Thelephora* and *Clavulina* secondary (**Figure S3a**). The plant-pathogen guild turned over sharply between land uses: the agricultural field was dominated by *Fusarium* (35% of pathogen reads), whereas forest soils were dominated by the root pathogens *Ilyonectria* (23% recent, 32% ancient) and *Ganoderma* (16% recent, 13% ancient), with *Fusarium* falling to 10% (**Figure S3b**). Saprotrophs shifted from a *Mortierella*-rich community in the agricultural fields (21%) to forests dominated by the soil yeast *Saitozyma* (44% recent, 54% ancient; **Figure S3c**).

Functional-guild inference was robust to the choice of annotation database (**Table 2**). FUNGuild and FungalTraits assigned a similar proportion of reads (69.3% and 70.7%, respectively). When tested identically, both returned concordant guild patterns: plant pathogens increased significantly with soil pH using both databases, while ectomycorrhizal fungi and saprotrophs showed no significant relationships in either. The databases differed mainly in resolution. FUNGuild left 20.1% of reads in an ambiguous multi-guild category, a category absent from FungalTraits, and therefore assigned fewer taxa to the saprotroph and plant-pathogen guilds (1,523 versus 4,248 ASVs for saprotrophs; 264 versus 554 for plant pathogens).

**Table 2.** Functional-guild inference under FUNGuild and FungalTraits.

|  | **FUNGuild** | **FungalTraits** |
|---|---|---|
| ASVs assigned to a guild (%) | 39.7 | 39.8 |
| Reads assigned to a guild (%) | 69.3 | 70.7 |
| Ambiguous reads/multi-guild category (%) | 20.1 | 0 |
| ECM: ASVs; reads (%); *ρ*(pH) (*p*) | 1005; 16.6; -0.33 (0.23) | 1109; 17.4; -0.31 (0.26) |
| Saprotroph: ASVs; reads (%); *ρ*(pH) (*p*) | 1523; 30.5; 0.13 (0.65) | 4248; 47.4; 0.30 (0.28) |
| Plant pathogen: ASVs; reads (%); *ρ*(pH) (*p*) | 264; 0.7; 0.68 (**0.007**) | 554; 1.2; 0.60 (**0.021**) |

### Co-occurrence structure of recent and ancient forest soils

Genus-level co-occurrence networks were inferred separately for recent and ancient forests at equal sampling effort, 42 plots per class, on a shared set of 312 genera (**Figure 4a**). The two networks, statistically similar, were compared by relabelling and refitting them (permutation test) and by bootstrapping plots within each class (**Table 3**). Modularity (*p* = 0.13), degree centralization (*p* = 0.34), and edge-sign balance (*p* = 0.12) fell within the permutation null, and the recent network’s slightly higher density and mean degree only reached the significance threshold (*p* = 0.050), with all bootstrap confidence intervals overlapping between classes. Both networks were moderately modular and dominated by positive associations, and Louvain clustering resolved a similar number of modules (11 recent, 12 ancient; **Figure 4b**), dominated in both by saprotrophs.

**Figure 4.**
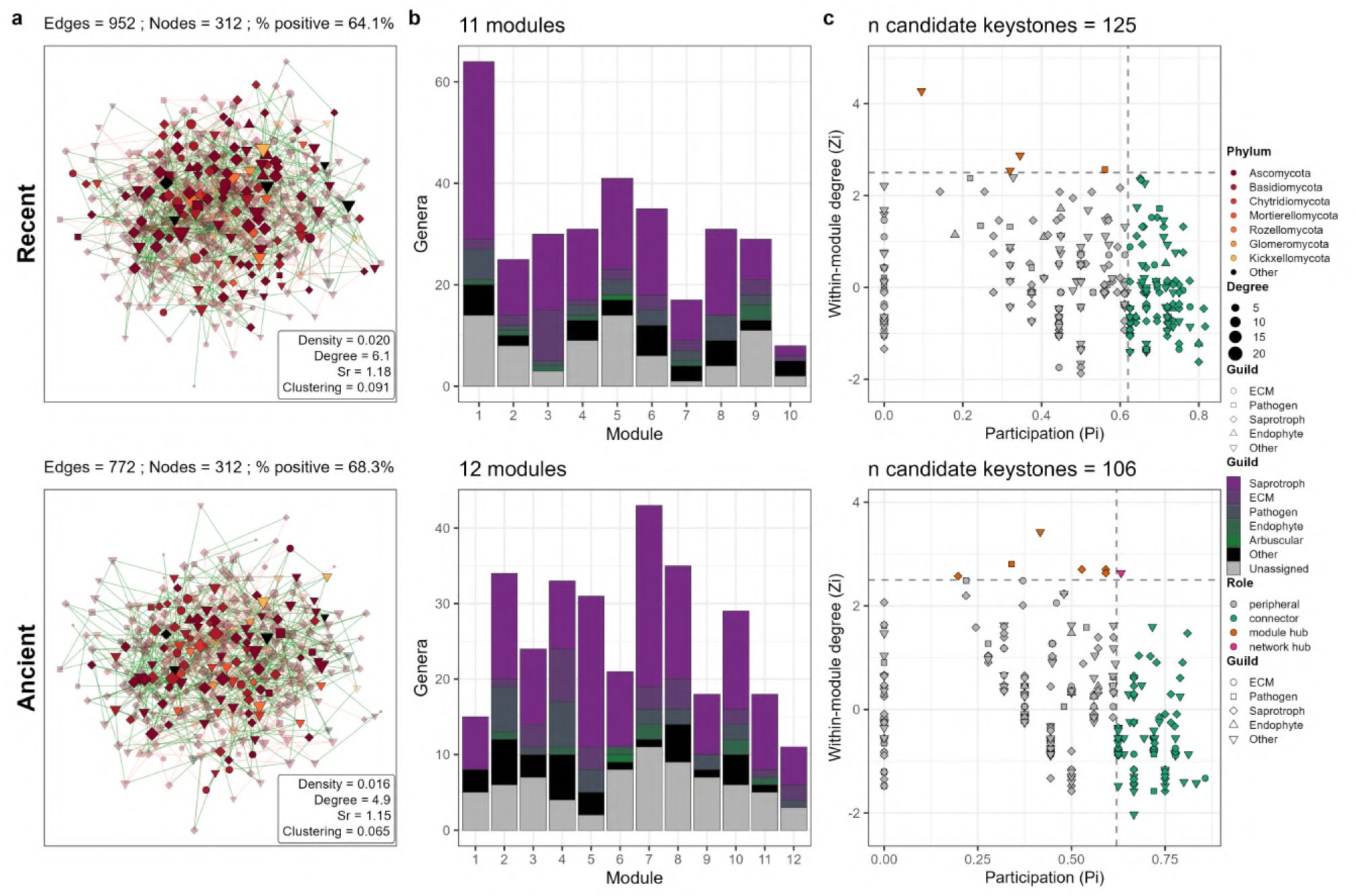
Genus-level co-occurrence networks of recent and ancient forest soils. Networks were inferred with SpiecEasi (Meinshausen-Bühlmann neighbourhood selection) at equal sampling effort (42 plots per class) on a shared set of 312 genera and share a single Fruchterman-Reingold layout. (**a**) Co-occurrence networks. Nodes are genera sized by degree, coloured by phylum and shaped by functional guild; candidate keystone genera are shown at full opacity; edges are coloured by association sign (green = positive, pink = negative). The inset reports network topology metrics. ( **b**) Louvain module composition coloured by guild. (**c**) Candidate keystone genera positioned by within-module connectivity (Zᵢ) and among-module connectivity (Pᵢ); points are coloured by topological role.

**Table 3.** Statistical comparison of the recent and ancient genus-level co-occurrence networks.

| Descriptor | Permutation *p* | Ancient bootstrap 95% CI | Recent bootstrap 95% CI |
|---|---|---|---|
| Density | **0.050** | 0.025 [0.022, 0.028] | 0.026 [0.023, 0.029] |
| Mean degree | **0.050** | 7.65 [6.79, 8.76] | 7.98 [7.17, 9.00] |
| Modularity | 0.129 | 0.393 [0.364, 0.429] | 0.393 [0.366, 0.418] |
| Degree centralization | 0.337 | 0.023 [0.017, 0.032] | 0.024 [0.017, 0.034] |
| Positive edges (%) | 0.119 | 64.0 [61.8, 66.8] | 61.9 [59.1, 64.6] |

Candidate keystone genera were almost exclusively module connectors (121 of 125 recent, 99 of 106 ancient), with only a few module hubs and one single whole-network hub (*Exophiala*) across both ancient and recent forests (**Figure 4c**; **Table S2**). Connectors were dominated by saprotrophs (67 of 125 recent, 46 of 106 ancient) and unassigned genera, and included ECM ( *Tomentella*, *Cenococcum*, *Hebeloma*) and plant-pathogen genera (*Ganoderma*, *Ciborinia*).

Co-occurrence fungal networks in both recent and ancient forests lost their largest connected component at nearly identical rates, when using targeted and random node removal (**Figure S4**). Individual associations were only partly reproducible across plot bootstraps, with roughly 33.4% and 32.9% of the edges in each network recurring in at least 50% of the resampled networks, 9.7% and 10.8% in at least 70%, and 1.7% and 1.2% in at least 90% in ancient and recent forests, respectively.

### Species reported as edible are concentrated in a few *Russula* taxa

Cross-referencing species-level assignments against a global mushroom edibility classification (Li *et al*., 2021), 129 of the detected fungal species matched taxa reported as edible or conditionally edible, spread across 69 genera (**Table S3)**. Read abundance within this pool was highly uneven. Eleven of the twenty most-read species were *Russula*, accounting for 74.4% of all mushroom edibility-assigned reads (**Figure 5a**). The other genera, including *Lactarius*, *Amanita*, *Clavulina* and boletes, each accounted for only a small fraction of the edible mushroom-forming reads.

**Figure 5.**
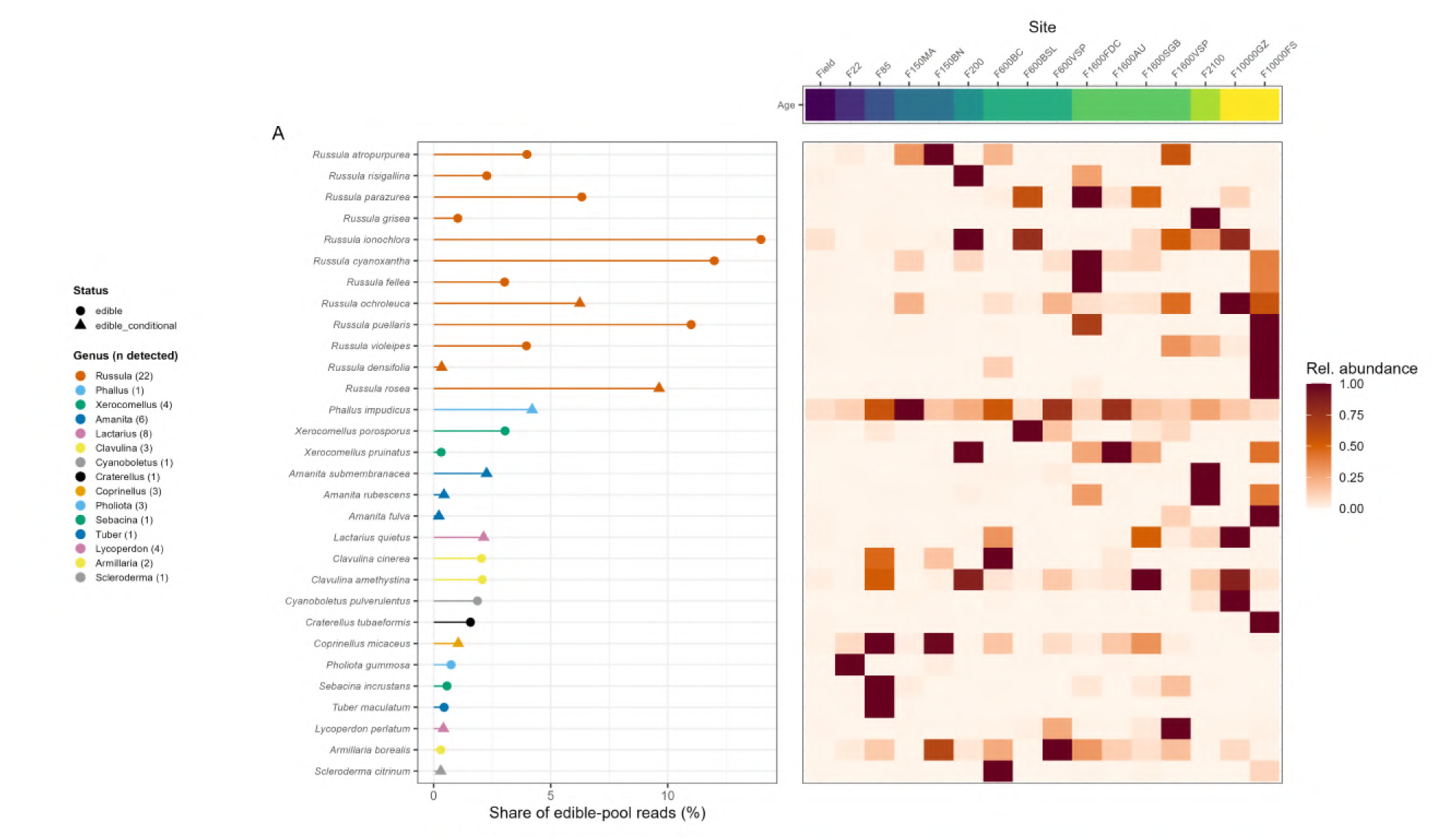
Species-level composition of reads assigned to mushroom-forming species reported as edible or conditionally edible along the afforestation chronosequence. ASVs resolved to species level were matched against the global edibility classification of Li *et al*. (2021). All panels show the proportion of DNA reads as a measure of the relative abundance in wild edible mushroom-forming species within the soil fungal community. (**a**) The 30 most abundant taxa of this pool, ranked by their share of edibility-assigned reads. Points are coloured by genus, with the (number of species per genus given between parentheses, and they are shaped by edibility status (edible or edible under conditions). ( **b**) Relative abundance of the same taxa across the 15 forest parcels and the agricultural field. Heat-map fill intensity is scaled to each taxon’s own maximum.

Edibility-assigned reads increased from 0.9% in the soil fungal community of the agricultural field to 7.2% in recent forests and 15.4% in ancient forests, and correlated negatively with soil pH at the site level (Spearman *ρ* = -0.57, *p* = 0.029, *n* = 15). Once *Russula* was removed the correlation dropped to *ρ* = -0.09 (*p* = 0.74). *Russula* species richness was similar throughout, close to a dozen per parcel in both recent and ancient forests (**Figure 5b**), indicating that the *Russula*-mediated increase in edible wild mushrooms in ancient forests, compared with that of recent forests, resulted from an increase in relative abundance rather than an increase in the number of edible species. Neither observed richness nor Shannon diversity of wild edible mushroom-forming taxa changed with forest age or soil pH.

## Discussion

Forests contribute to sustain terrestrial biodiversity, ecosystem services, and climate regulation, while being influenced by soil fungal communities (Hawkins *et al*. 2023, Besnard *et al*. 2025, FAO 2025, Markuljaková *et al*. 2026). Here, we investigated how a multi-millennial afforestation chronosequence shapes the community composition, functions, co-occurrence networks, and wild edible mushroom-forming taxa of fungal communities in forest soils. Community composition tracked a continuous forest age-soil pH gradient while α-diversity showed only a weak decline in richness and co-occurrence network architecture remained largely conserved even under contrasting duration of forest occupation by thousand years. The most consistent functional signals were (i) a continuous decline in plant pathogens in soils of ancient forests; (ii) a shift in ECM exploration types towards contact types, primarily driven by an increasing dominance of ECM *Russula*; and (iii) a soil relative increase of edible mushroom-forming fungi, also explained by the same dominant genus.

### A coupled age-pH gradient organises the soil mycobiota

Soil fungal composition tracked the continuous gradient of stand age and soil pH far more closely than the categorical contrast between recent and ancient forests. This result is consistent with the well-established role of soil pH as a major determinant of microbial community composition (Rousk *et al*. 2010, Labouyrie *et al*. 2023). For instance, a large-scale European study showed that pH together with other soil properties influenced fungal community composition and α-diversity, although the latter was more strongly influenced by vegetation cover (Labouyrie *et al*. 2023). At the same time, afforestation is a well-documented driver of progressive soil acidification (Yuan *et al*. 2023), and this legacy can persist for centuries to millennia, at least in loessic soils (Brasseur *et al*. 2018). In the present study, age and pH proved statistically inseparable while pH showed no spatial structure, so the data support interpretation of age and pH as a single coupled gradient rather than as independent predictors. Nonetheless, as such coupling is most likely a natural consequence of long-term processes, controlling for their individual effects is inherently constrained by the large timescale, and therefore beyond our current scope.

Our study also suggests that the multi-millennia afforestation age gradient leads to a weak decline in local soil fungal richness. Richness decreased with forest age, in line with the declines frequently reported under continued acidification and increasing trophic specialisation (Panico *et al*. 2025), although this decline was weak and only marginally significant, and Shannon diversity did not change significantly. Along the coupled age-pH gradient, composition changed far more clearly than the number of coexisting taxa. Moreover, composition turned over as predicted, but not through a phylum-level increase in *Basidiomycota* or a general increase in ECM fungi. Instead, the shift towards taxa associated with acidic soils was concentrated primarily in *Russula* genus. This limited change in local diversity across thousands of years of forest occupation might be explained by a combination of ecological processes. An increasing environmental filtering, due to gradual soil acidification, might select for a limited number of taxa specialised in acidic soil niches (Kraft *et al*. 2015, Hujslová *et al*. 2017). In addition, local community saturation, combined with a potential limited regional pool of these specialized taxa, may promote continued species turnover rather than accumulation (Fukami 2004), thereby constraining diversity despite the multi-millennial opportunities for new taxa to establish.

### A *Russula*-driven shift in ectomycorrhizal exploration types and edible mushrooms

The ECM fungi were near-absent from the agricultural field and established across all forest stands, with *Russula* becoming increasingly dominant towards the older stands. A similar trend has been reported in younger forest successions, with *Cortinarius* and *Russula* increasing in older *Pinus sylvestris* stands as soil pH declined (Kyaschenko *et al*. 2017), and *Russula* gaining dominance on the roots of older *Pinaceae*, alongside *Piloderma*, *Sebacina*, and *Tomentella* (Zhao *et al*. 2025). Similarly, *Russula* was also among the most species-rich ECM genera in red spruce forest with an estimated age of 9000 years, alongside *Cenococcum*, *Cortinarius* and *Piloderma* (Avis and Warburton 2026). The relatively longer timescale of our chronosequence suggests that Russula may be a predominant ECM genus in forests preserved for thousands of years, consistent with its belonging to one of the most species-rich and globally radiated ectomycorrhizal clades (Looney *et al*. 2016). However, older chronosequences could potentially unveil new patterns. In contrast to our study, ECM richness declined with soil pH and phosphorus along a 2-million-year Australian dune chronosequence (Albornoz *et al*. 2016), and soil microbial biomass, activity and faunal density all declined along a 290,000-year New Zealand terrace chronosequence (Williamson, Wardle, and Yeates 2005). Extending chronosequences even further could potentially reveal additional fungal patterns in habitats with known persistent forest occupation. Nevertheless, the absence of a clear decline in ECM or overall fungal richness, with age in our study could still result from differences in habitat, land-use history, its duration, or their combination.

In our study, as soils acidified, the relative contribution of contact and short-distance exploration types increased, opposite to the rise in medium- and long-distance types commonly reported for relatively shorter stand age gradients (Guo *et al*. 2025). The apparent shift in ECM exploration types was largely attributable to *Russula*, which accounted for 58% of ECM reads. Contact exploration types increased towards the more acidic end of the gradient, but this relationship disappeared after *Russula* was removed. The pattern therefore reflects taxonomic replacement rather than a community-wide shift in exploration strategy. This distinction is important because exploration types are morphological categories and do not necessarily translate directly into fungal foraging behaviour (Jörgensen *et al*. 2023, Mansfield *et al*. 2026). The increasing dominance of *Russula* is consistent with its occurrence in older forest stands (Kyaschenko *et al*. 2017), as well as with its tolerance of acidic conditions (Agerer, Taylor, and Treu 1998).

By mapping our soil mycobiota onto an independent use-based classification of edible mushrooms (Li *et al*. 2021), *Russula* emerged again as the dominant edible genus, mirroring its dominance within the ECM functional guild. The relative abundance of edible taxa increased along the afforestation gradient, but this increase was almost entirely attributable to *Russula* and disappeared after its removal. Thus, the apparent increase in edible fungi does not represent a broad community-wide response, but rather provides an independent indication of the increasing contribution of *Russula* to older forest fungal communities. A recent comparison of soil metabarcoding and traditional fruit-body inventories found these two different methods to generally generate comparable fungal community patterns, with some limitations (Blaschke *et al*. 2023). However, the correspondence between soil DNA reads and harvestable mushroom still remains uncertain. Our results should therefore be interpreted only as an indirect indication of potential changes in edible-mushroom productivity across the multi-millennial forest chronosequence, rather than actual changes in mushroom productivity.

### Selective shifts in inferred functional traits and pathogen taxa

The clearest and most consistent functional response of soil fungal communities along the forest age gradient was the decline of plant pathogens, along with soil acidification, which was consistent across annotation databases. Wood-decay fungi and plant pathogens also changed along the gradient, but not in the direction expected based on knowledge from stand age alone. The relative abundance of wood decayers declined as soils acidified, instead of rising with the deadwood accumulation that is normally anticipated in ageing stands (Fukasawa 2021). This decline, despite the increasing stand age, is consistent with a stronger association with soil chemistry than with stand age alone, although substrate availability was not measured in our study. In contrast to the ECM exploration-type signal we observed, the decline in wood decayers was not carried by a few dominant genera. On the contrary, our sensitivity analysis excluding the two most abundant wood decayers, *Chloridium* and *Calocera*, even slightly strengthened the observed correlation.

The taxonomic identity of potential plant pathogens turned over sharply: the agricultural field was dominated by *Fusarium*, whereas forest soils were dominated by the root pathogens *Ilyonectria* and *Ganoderma*. This transition from a crop-associated pathogen legacy to a forest root-pathogen assemblage is consistent with the well-documented association of *Fusarium* with agricultural and disturbed soils (Shi *et al*. 2019, Labouyrie *et al*. 2023) and of *Ilyonectria*/*Neonectria* with woody roots (Mora-Sala *et al*. 2018, Brumat *et al*. 2025). Because the agricultural field comprised a single site, this contrast is descriptive rather than a test of land-use effects. Furthermore, plant pathogens and animal parasites responded in the opposite directions of each other along the forest age-soil pH gradient, with the former decreasing and the latter increasing. It is tempting to speculate that this increase in animal parasites could be related to a potential rise in animal hosts. For instance, total soil microarthropod abundance can gradually increase from agricultural soils across recent post-agricultural forests towards ancient forests with at least 160 years (Delcourt *et al*. 2023). Moreover, a similar directional sorting appears among other individual ecological roles in our study. Ancient forests were enriched in mycorrhizal and root-associated fungi (*Piloderma*, *Imleria*, the ericoid *Oidiodendron* and the dark-septate *Leptodontidium*), while recent forests were enriched in yeasts and fast-growing saprotrophs (*Apiotrichum*, *Cutaneotrichosporon*, *Tausonia*, *Preussia*). This progression from fast-growing decomposers toward slower, host-associated fungal symbionts is most likely a result of a shifting balance between fungal saprotrophy and symbiosis during long-term forest succession (Fernandez and Kennedy 2016).

### Taxonomic turnover with similar inferred network structure

At the level of fungal co-occurrence networks, our results show that the composition of the networks in recent and ancient forests turned over, but their overall structure did not. Recent and ancient forests had networks of similar density, modularity and candidate keystone organisation, and both lost connectivity at the same rate under simulated nodes removal. This is contrary to our hypothesis, and to the trend reported along most successional and restoration gradients, where soil networks tend to become larger, more connected and more modular as the system ages (Morriën *et al*. 2017). This discrepancy may reflect primarily differences in timescale, with network restructuring being easier to detect in the first decades or centuries after afforestation, whereas over millennia, it may have long since reached a plateau, making architectural differences harder to observe. This may be further explained by the comparatively high stability of fungal networks. For instance, de Vries *et al*. (2018) showed that fungal co-occurrence structure resists perturbation better than that of bacteria, in a way that resembles the near-identical topology and robustness of the recent and ancient networks observed in our study. However, this conservation should be read with caution, as inferred marker-gene networks represent statistical associations rather than verified interactions (Röttjers and Faust 2018). For instance, we observed that only 9.7% of ancient and 10.8% of recent edges recurred in at least 70% of plot resamples, so the similarity holds for the overall architecture but not for individual edges or candidate keystone taxa.

Overall, our study across a 22- to 10000-year chronosequence shows a progressive effect of afforestation age on the taxonomic turnover of soil fungal communities. However, as with many chronosequence studies, it carries the inherent caveat of space-for-time substitution (Walker *et al*. 2010), which, as discussed above, for our extremely long-term forest chronosequence also reflects a pH-for-time covariation. While we did our best to address the former through careful study design, the latter is most likely a largely unavoidable constraint arising from the long-term natural processes in forest ecosystems. Moreover, the observed fungal taxonomic turnover was accompanied by only a weak decline in local richness, without significant change in Shannon diversity, and by no major change in genus-level co-occurrence network structure. Functional responses were selective, with plant-pathogen taxa declining, and shifted from agricultural (*Fusarium*) to forest root pathogens, while ECM exploration types moved towards contact types, rather than to long-distance types, and were primarily driven by the *Russula* genus. The same genus explained the increase of wild edible mushrooms-forming fungi observed in ancient forests. Finally, we did not capture some trends observed by others using shorter chronosequences, possibly because intermediate-stage changes in diversity or community architecture may attenuate or stabilise relatively very early in longer forest histories, as represented by our study. Our results offer, therefore, a rare glimpse into how multi-millennial forest processes can shape soil fungal communities and what their trajectories may look like far beyond several human generations and even civilizations.

## Authorship contribution statement

Romain Darriaut: Conceptualization, Data curation, Formal analysis, Methodology, Validation, Visualization, Writing -original draft; Baptiste Bertaud: Formal analysis, Software; Clément Baracchini: Investigation; Jonathan Lenoir: Investigation, Writing – review & editing; Fabien Spicher: Investigation, Writing – review & editing; Laurie Habermacher: Investigation, Writing – review & editing; Hélène Horen: Conceptualization, Investigation, Writing -review & editing; Boris Brasseur: Conceptualization, Investigation, Resources, Writing - review & editing; Marco Cosme: Conceptualization, Data curation, Formal analysis, Funding acquisition, Investigation, Project administration, Supervision, Writing -review & editing

## Acknowledgements

This work was supported by M.C.’s Chaire de Professeur Junior, funded by the French Ministry of Higher Education, Research and Space, with research funding provided by the French National Research Agency. R.D. was supported by the PoMiFrance project (HDF012684), co-funded by the Université de Picardie Jules Verne and the European Union through the European Regional Development Fund (ERDF/FEDER), under the Hauts-de-France FEDER-FSE+-FTJ 2021-2027 programme managed by the Région des Hauts-de-France. The authors thank Margot Leborgne for generating the study-area map (Figure 1a) in QGIS, Roméo Costa and Antonin Dion for the DNA extractions, and Laurent Gutierrez and Gaëlle Mongelard for the technical support provided through the Regional Resource Centre for Molecular Biology.

## Data availability

Raw ITS1 sequencing reads (paired-end FASTQ files) of the 93 soil samples and of the three negative controls (DNA extraction, first-step PCR and indexing PCR) have been deposited in the NCBI Sequence Read Archive under BioProject accession PRJNA1543817 (BioSamples SAMN64199292 to SAMN64199387).

## Bibliography

Abarenkov K, Nilsson RH, Larsson KH et al. The UNITE database for molecular identification and taxonomic communication of fungi and other eukaryotes: sequences, taxa and classifications reconsidered. Nucleic Acids Res 2024;52(D1):D791–7. 10.1093/nar/gkad1039.

Agerer R, Taylor AFS, Treu R. Effects of acid irrigation and liming on the production of fruit bodies by ectomycorrhizal fungi. Plant Soil 1998;199(1):83–9. 10.1023/A:1004206512687.

Albornoz FE, Teste FP, Lambers H et al. Changes in ectomycorrhizal fungal community composition and declining diversity along a 2-million-year soil chronosequence. Mol Ecol 2016;25(19):4919–29. 10.1111/mec.13778.

Antoine P, Catt J, Lautridou J-P et al. The loess and coversands of northern France and southern England. J Quat Sci 2003;18(3–4):309–18. 10.1002/jqs.750.

Avis P, Warburton E. The ectomycorrhizal fungal communities of 9000-year-old red spruce forests on a coastal island of northeastern North America. Mycorrhiza 2026;36(4):35. 10.1007/s00572-026-01282-3.

Besnard S, Heinrich VHA, Carvalhais N et al. Global covariation of forest age transitions with the net carbon balance. Nat Ecol Evol 2025;9(10):1848–60. 10.1038/s41559-025-02821-5.

Blaschke M, Siemonsmeier A, Harjes J et al. Comparison of survey methods for fungi using metabarcoding and fruit body inventories in an altitudinal gradient. Arch Microbiol 2023;205(7):269. 10.1007/s00203-023-03606-9.

Bossuyt B, Deckers J, Hermy M. A field methodology for assessing man-made disturbance in forest soils developed in loess. Soil Use Manag 1999;15(1):14–20. 10.1111/j.1475-2743.1999.tb00056.x.

Brasseur B, Spicher F, Lenoir J et al. What deep-soil profiles can teach us on deep-time pH dynamics after land use change? Land Degrad Dev 2018;29(9):2951–61. 10.1002/ldr.3065.

Brumat ACL, Auer CG, Tessmann DJ et al. Ilyonectria Species Associated With Tree Decline in Pinus taeda in Brazil. J Phytopathol 2025;173(4). 10.1111/jph.70120.

Callahan BJ, McMurdie PJ, Rosen MJ et al. DADA2: High-resolution sample inference from Illumina amplicon data. Nat Methods 2016;13(7):581–3. 10.1038/nmeth.3869.

Delcourt N, Dupuy N, Rébufa C et al. Rapid Assessment of Land Use Legacy Effect on Forest Soils: A Case Study on Microarthropods Used as Indicators in Mediterranean Post-Agricultural Forests. Forests 2023;14:2223. 10.3390/f14112223.

FAO. Global Forest Resources Assessment 2025. FAO: FAO, 2025. 10.4060/cd6709en.

Fernandez CW, Kennedy PG. Revisiting the ‘Gadgil effect’: do interguild fungal interactions control carbon cycling in forest soils? New Phytol 2016;209(4):1382–94. 10.1111/nph.13648.

Fukami T. Community assembly along a species pool gradient: implications for multiple-scale patterns of species diversity. Popul Ecol 2004;46(2):137–47. 10.1007/s10144-004-0182-z.

Fukasawa Y. Ecological impacts of fungal wood decay types: A review of current knowledge and future research directions. Ecol Res 2021;36(6):910–31. 10.1111/1440-1703.12260.

Gardes M, Bruns TD. ITS primers with enhanced specificity for basidiomycetes - application to the identification of mycorrhizae and rusts. Mol Ecol 1993;2(2):113–8. 10.1111/j.1365-294X.1993.tb00005.x.

Guimerà R, Amaral LAN. Cartography of complex networks: modules and universal roles. J Stat Mech Theory Exp 2005;2005(02):P02001. 10.1088/1742-5468/2005/02/P02001.

Guo W, Wang C, Brunner I et al. A global synthesis reveals that environmental factors drive the proportion of ectomycorrhizal exploration types. Geoderma 2025;460(March):117430. 10.1016/j.geoderma.2025.117430.

Hawkins HJ, Cargill RIM, Van Nuland ME et al. Mycorrhizal mycelium as a global carbon pool. Curr Biol 2023;33(11):R560–73. 10.1016/j.cub.2023.02.027.

Heijden MGA van der, Martin FM, Selosse M et al. Mycorrhizal ecology and evolution: the past, the present, and the future. New Phytol 2015;205(4):1406–23. 10.1111/nph.13288.

Högberg MN, Högberg P. Extramatrical ectomycorrhizal mycelium contributes one-third of microbial biomass and produces, together with associated roots, half the dissolved organic carbon in a forest soil. New Phytol 2002;154(3):791–5. 10.1046/j.1469-8137.2002.00417.x.

Hujslová M, Kubátová A, Bukovská P et al. Extremely Acidic Soils are Dominated by Species-Poor and Highly Specific Fungal Communities. Microb Ecol 2017;73(2):321–37. 10.1007/s00248-016-0860-3.

Jörgensen K, Clemmensen KE, Wallander H et al. Do ectomycorrhizal exploration types reflect mycelial foraging strategies? New Phytol 2023;237(2):576–84. 10.1111/nph.18566.

Kraft NJB, Adler PB, Godoy O et al. Community assembly, coexistence and the environmental filtering metaphor. Funct Ecol 2015;29(5):592–9. 10.1111/1365-2435.12345.

Kurtz ZD, Müller CL, Miraldi ER et al. Sparse and Compositionally Robust Inference of Microbial Ecological Networks. PLOS Comput Biol 2015;11(5):e1004226. 10.1371/journal.pcbi.1004226.

Kyaschenko J, Clemmensen KE, Hagenbo A et al. Shift in fungal communities and associated enzyme activities along an age gradient of managed *Pinus sylvestris* stands. ISME J 2017;11(4):863– 74. 10.1038/ismej.2016.184.

Labouyrie M, Ballabio C, Romero F et al. Patterns in soil microbial diversity across Europe. Nat Commun 2023;14(1):3311. 10.1038/s41467-023-37937-4.

Legendre P, Gallagher ED. Ecologically meaningful transformations for ordination of species data. Oecologia 2001;129(2):271–80. 10.1007/s004420100716.

Li H, Tian Y, Menolli N et al. Reviewing the world’s edible mushroom species: A new evidence-based classification system. Compr Rev Food Sci Food Saf 2021;20(2):1982–2014. 10.1111/1541-4337.12708.

Lindahl BD, Clemmensen KE, Stendahl J et al. Long-term effects of clear-cutting forestry on ectomycorrhizal fungi in boreal forest. New Phytol 2026;251(5):2818–31. 10.1111/nph.71165.

Looney BP, Ryberg M, Hampe F et al. Into and out of the tropics: global diversification patterns in a hyperdiverse clade of ectomycorrhizal fungi. Mol Ecol 2016;25(2):630–47. 10.1111/mec.13506.

Mansfield TM, Zarsav A, Cox F et al. Ecological and genomic variation in ectomycorrhizal fungal exploration types. New Phytol published online 5 Apr. 2026. 10.1111/nph.71157.

Markuljaková K, Svitok M, Mikoláš M et al. Old-growth mixed beech-dominated forests continue accumulating carbon with advancing age. For Ecosyst 2026;15:100411. 10.1016/j.fecs.2025.100411.

Martin F, Tan H. Saprotrophy-to-symbiosis continuum in fungi. Curr Biol 2025;35(11):R469–75. 10.1016/j.cub.2025.01.032.

McMurdie PJ, Holmes S. Waste Not, Want Not: Why Rarefying Microbiome Data Is Inadmissible. PLoS Comput Biol 2014;10(4):e1003531. 10.1371/journal.pcbi.1003531.

Mora-Sala B, Cabral A, León M et al. Survey, Identification, and Characterization of Cylindrocarpon-Like Asexual Morphs in Spanish Forest Nurseries. Plant Dis 2018;102(11):2083–100. 10.1094/pdis-01-18-0171-re.

Morriën E, Hannula SE, Snoek LB et al. Soil networks become more connected and take up more carbon as nature restoration progresses. Nat Commun 2017;8. 10.1038/ncomms14349.

Nguyen NH, Song Z, Bates ST et al. FUNGuild: An open annotation tool for parsing fungal community datasets by ecological guild. Fungal Ecol 2016;20:241–8. 10.1016/j.funeco.2015.06.006.

Nilsson RH, Larsson KH, Taylor AFS et al. The UNITE database for molecular identification of fungi: handling dark taxa and parallel taxonomic classifications. Nucleic Acids Res 2019;47(D1):D259–64. 10.1093/nar/gky1022.

Panico SC, Alberti G, Foscari A et al. Bacterial and Fungal Communities Respond Differently to Changing Soil Properties Along Afforestation Dynamic. Microb Ecol 2025;88(1):2. 10.1007/s00248-025-02500-9.

Põlme S, Abarenkov K, Henrik Nilsson R et al. FungalTraits: a user-friendly traits database of fungi and fungus-like stramenopiles. Fungal Divers 2020;105(1):1–16. 10.1007/s13225-020-00466-2.

Radujković D, Van Diggelen R, Bobbink R et al. Initial soil community drives heathland fungal community trajectory over multiple years through altered plant–soil interactions. New Phytol 2020;225(5):2140–51. 10.1111/nph.16226.

Röttjers L, Faust K. From hairballs to hypotheses–biological insights from microbial networks. FEMS Microbiol Rev 2018;42(6):761–80. 10.1093/femsre/fuy030.

Rousk J, Bååth E, Brookes PC et al. Soil bacterial and fungal communities across a pH gradient in an arable soil. ISME J 2010;4(10):1340–51. 10.1038/ismej.2010.58.

Segata N, Izard J, Waldron L et al. Metagenomic biomarker discovery and explanation. Genome Biol 2011;12(6):R60. 10.1186/gb-2011-12-6-r60.

Shi L, Dossa GGO, Paudel E et al. Changes in fungal communities across a forest disturbance gradient. Appl Environ Microbiol 2019;85(12). 10.1128/AEM.00080-19.

Slessarev EW, Lin Y, Bingham NL et al. Water balance creates a threshold in soil pH at the global scale. Nature 2016;540(7634):567–9. 10.1038/nature20139.

Smith DP, Peay KG. Sequence depth, not PCR replication, improves ecological inference from next generation DNA sequencing. PloS one 2014;9(2),e90234. 10.1371/journal.pone.0090234

Soudzilovskaia NA, Van Bodegom PM, Terrer C et al. Global mycorrhizal plant distribution linked to terrestrial carbon stocks. Nat Commun 2019;10(1):5077. 10.1038/s41467-019-13019-2.

Stewart JD, Bisot C, Cargill RIM et al. Global density and biomass of arbuscular mycorrhizal fungal networks. Science 2026;392(6803):1171–6. 10.1126/science.adu4373.

Tanunchai B, Ji L, Schroeter SA et al. FungalTraits vs. FUNGuild: Comparison of Ecological Functional Assignments of Leaf- and Needle-Associated Fungi Across 12 Temperate Tree Species. Microb Ecol 2023;85(2):411–28. 10.1007/s00248-022-01973-2.

Tedersoo L, Bahram M, Põlme S et al. Global diversity and geography of soil fungi. Science 2014;346(6213). 10.1126/science.1256688.

Vries FT de, Griffiths RI, Bailey M et al. Soil bacterial networks are less stable under drought than fungal networks. Nat Commun 2018;9(1). 10.1038/s41467-018-05516-7.

Walker LR, Wardle DA, Bardgett RD et al. The use of chronosequences in studies of ecological succession and soil development. J Ecol 2010;98(4):725–36. 10.1111/j.1365-2745.2010.01664.x.

White TJ, Bruns TD, Lee SB et al. Amplification and direct sequencing of fungal ribosomal RNA genes for phylogenetics. In: Innis MA, Gelfand DH, Sninsky JJ et al. (eds.), PCR Protocols: A Guide to Methods and Applications. United States: Academic Press, Inc., 1990, 315–22. 10.1016/b978-0-12-372180-8.50042-1.

Williamson WM, Wardle DA, Yeates GW. Changes in soil microbial and nematode communities during ecosystem decline across a long-term chronosequence. Soil Biol Biochem 2005;37(7):1289–301. 10.1016/j.soilbio.2004.11.025.

Yuan C, Wu F, Peng Y et al. Pain or gain: the dual role of afforestation effects on soil pH at the global scale. Plant Soil 2023;493(1–2):617–28. 10.1007/s11104-023-06254-6.

Zhao D, Wei Y, Cao T et al. Convergence of root ectomycorrhizal fungal communities across Pinaceae developmental stages in temperate forests in northeastern China. iScience 2025;28(6):112754. 10.1016/j.isci.2025.112754.

