## Supplemental Data 1 for "Multi-millennial afforestation gradually shapes soil fungal communities"

### Supplementary figures

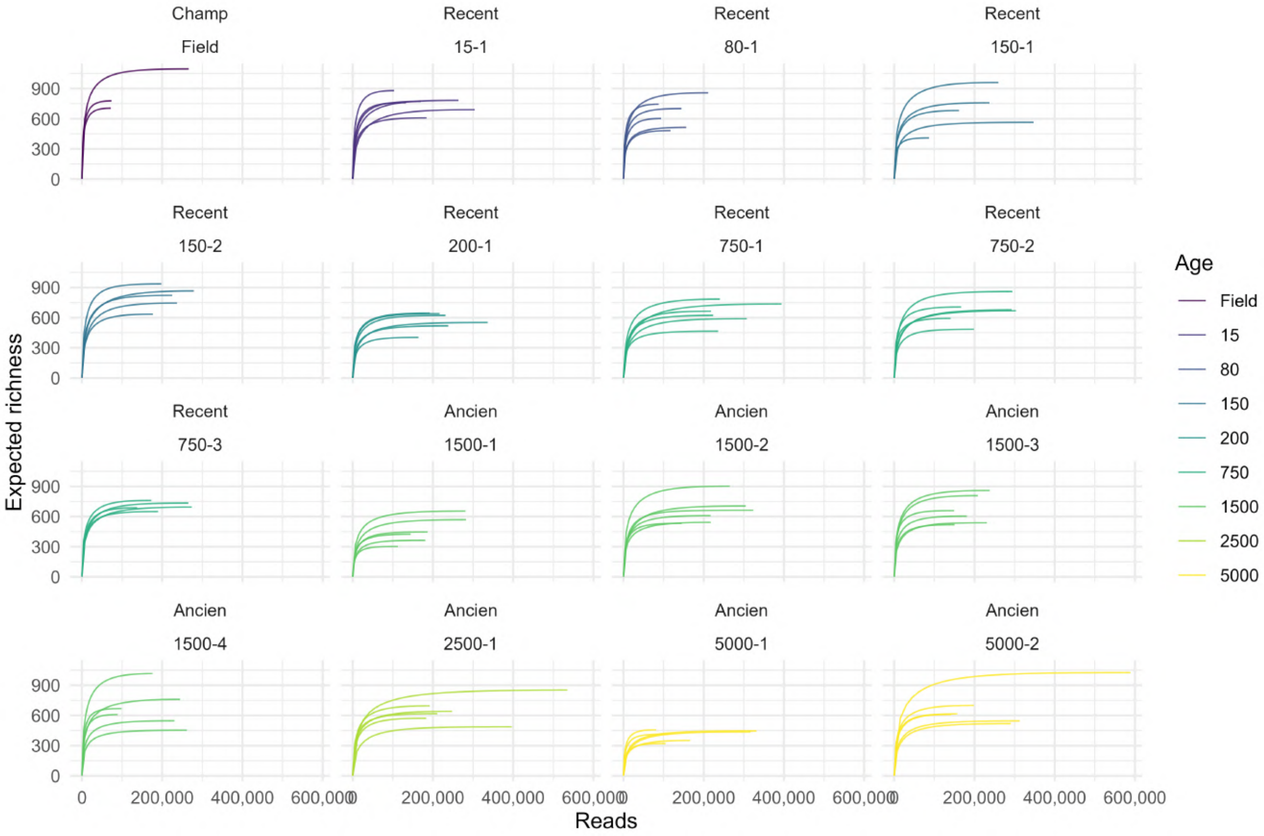


**Figure S1. Sample-based rarefaction curves.** Rarefaction of ASV richness for all 90 samples, faceted by parcel and coloured by afforestation age. Curves approaching a plateau indicate near-complete recovery of richness at the sequencing depth used.

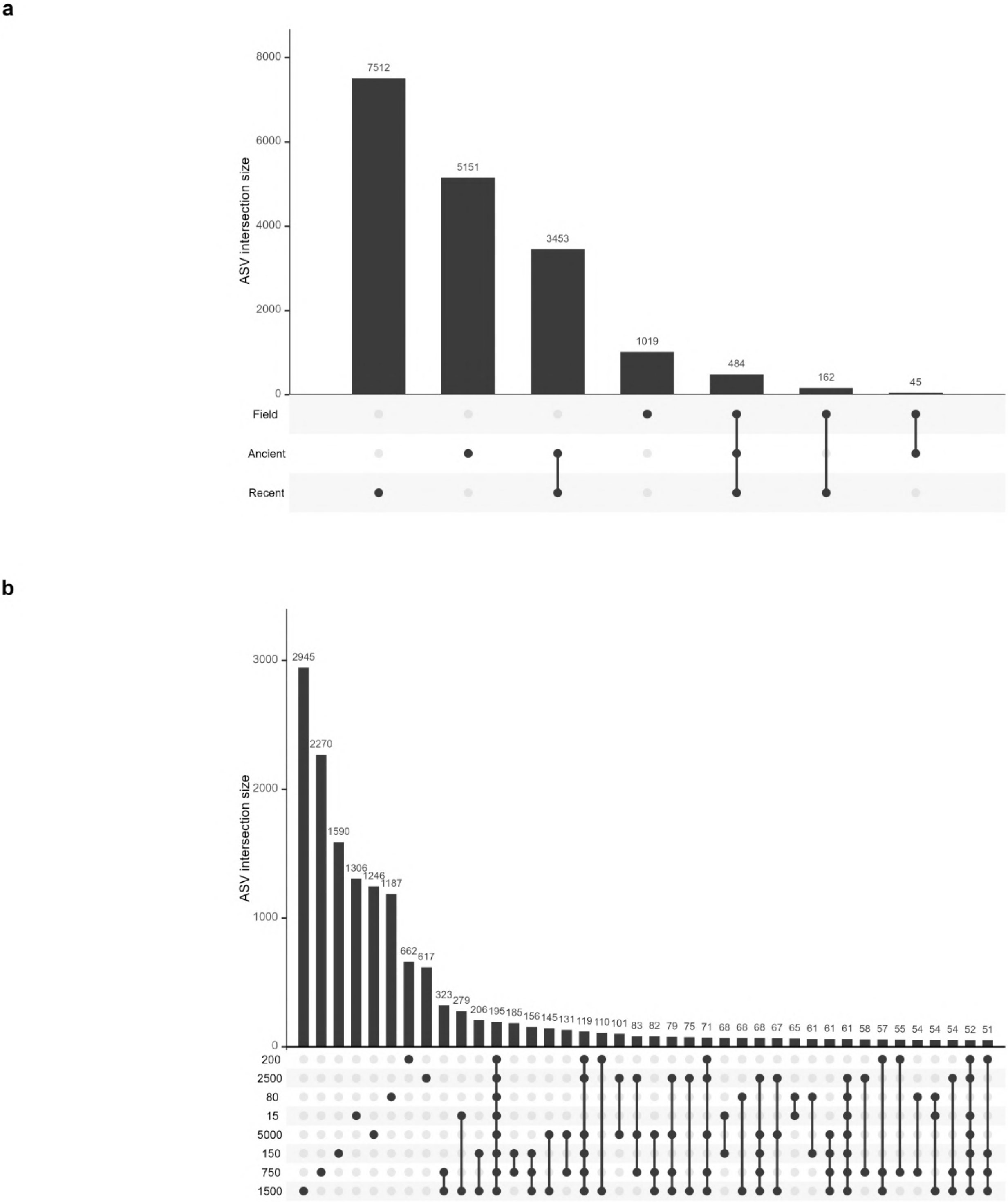


**Figure S2. Sharing of fungal ASVs across the afforestation gradient.** Presence is defined as detection in at least one sample of a group, (**a**) among age classes and (**b**) among the eight afforestation-age modalities.

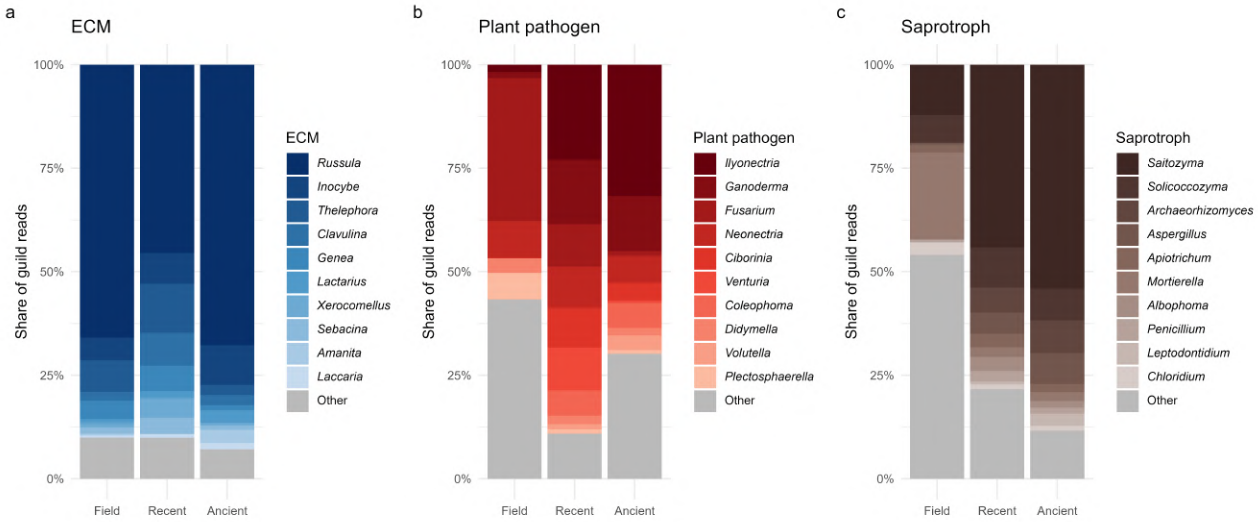


**Figure S3. Genus composition within the three focal FungalTraits guilds along the afforestation gradient.** Stacked bars show the within-guild relative abundance of the most abundant genera for (**a**) ectomycorrhizal fungi, (**b**) plant pathogens, and (**c**) saprotrophs, by age class (Field, Recent, Ancient).

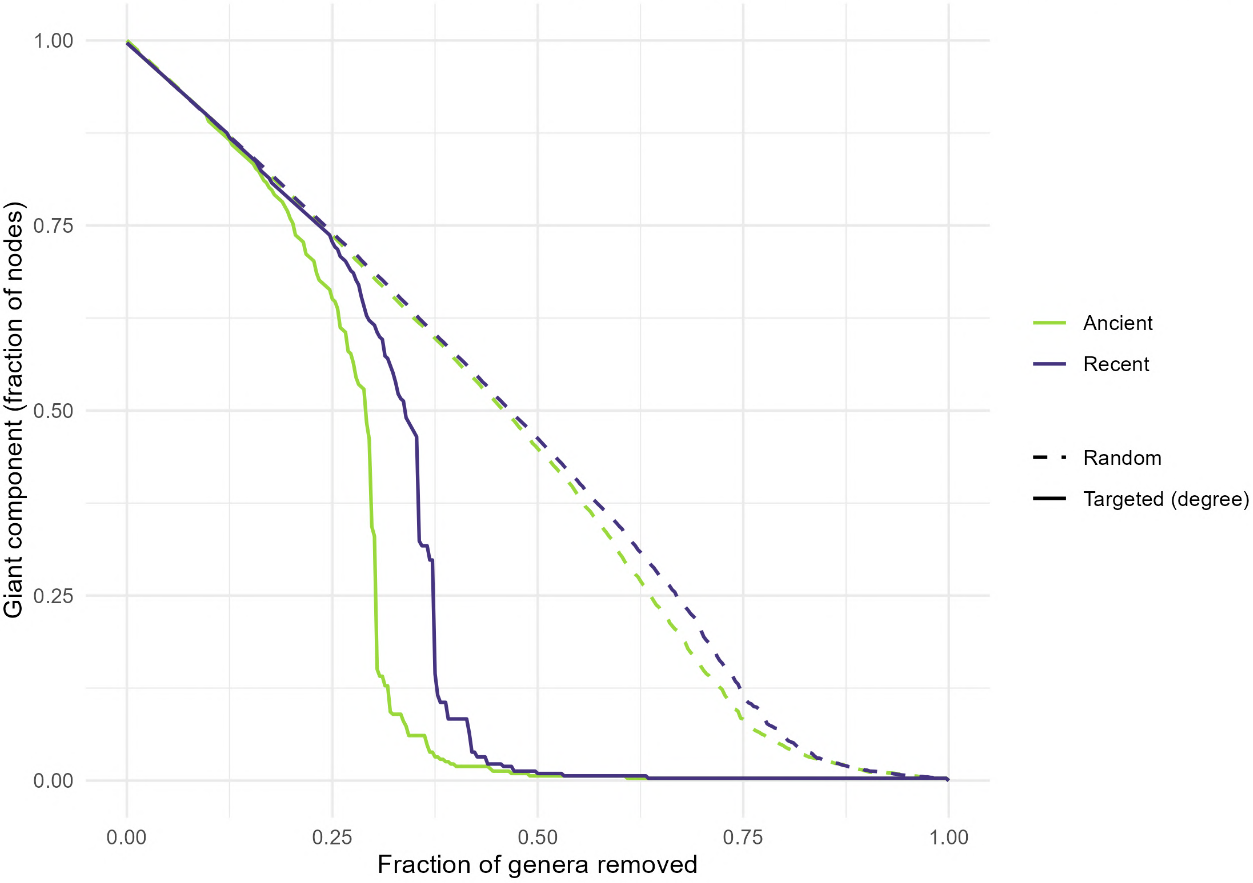


**Figure S4**. **Robustness of the recent and ancient co-occurrence networks to node removal.** For each network, the fraction of nodes retained in the largest connected component is plotted as nodes are removed in decreasing order of degree (targeted, hub-first) or at random. Recent and ancient networks lose connectivity at nearly identical rates under both regimes, indicating comparable structural robustness across stand age.

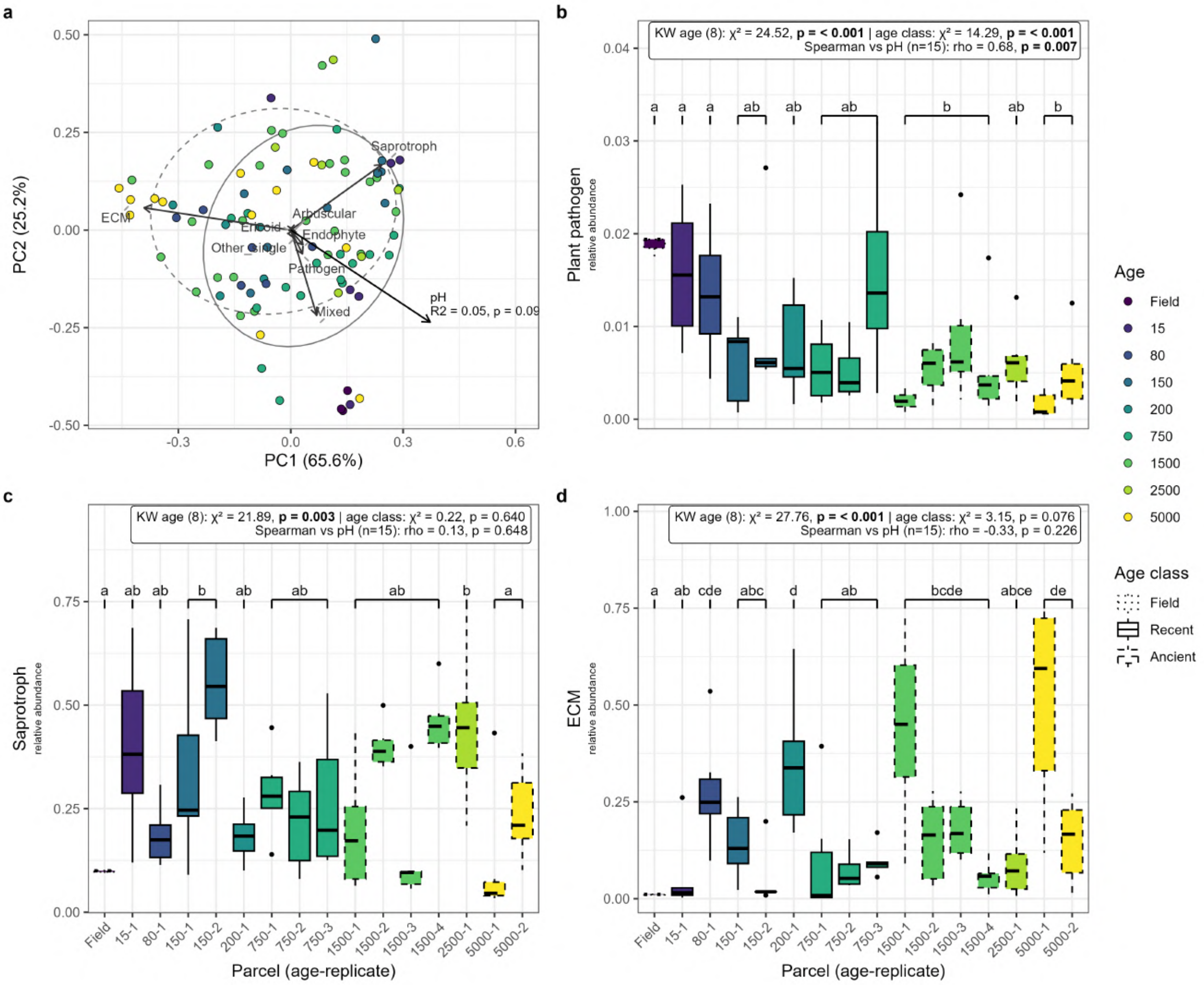



**Figure S5. Guild-level functional response of the soil fungal community to the afforestation gradient.** Fungal guilds, assigned with FUNGuild are expressed as community-wide relative abundances. **(a)** Hellinger-based principal component analysis of the functional-guild composition. Points are samples coloured by afforestation age; diamonds are age-modality centroids; grey ellipses are 68 % normal ellipses for the Recent and Ancient classes; black arrows are guild loadings; soil pH is fitted post hoc (envfit). The inset gives the site-level PERMANOVA ($n = 15$ forest parcels). Community-wide relative abundance of plant pathogens (**b**), saprotrophs (**c**) and ECM (**d**). Each box is one parcel (its six plots; Field = agricultural baseline, three samples) filled by afforestation age and outlined by age class. Letters are a Dunn/BH compact-letter display across the field and eight age modalities. Insets report also the Pearson correlation between parcel-mean abundance and soil pH at site level ($n = 15$ forest parcels).

### Supplementary tables

**Table S1. Geohistory and geohistorical arguments of the studied parcels over the afforestation chronosequence**. Reference date of soil sample collection is 2021AD (*Anno Domini, Gregorian calendar*). AD02, AD59, AD60 and AD62 refer to the Departmental Archives of Aisne, Nord, Oise and Pas-de-Calais (France), respectively, followed by the archival reference code. AN refers to the French National Archives (Archives Nationales), BNF stands for the National Library of France (Bibliothèque Nationale de France) and ark:/XXXXXXXX (example ark:/12148/cb40622478f) the online catalog reference code. DB Patriarche is the database of archeological and historical site managed by the Directorate of Cultural Affairs (Direction Régionale des Affaires Culturelles - DRAC). It is highly likely that the forest and/or agrarian histories of the studied parcels were punctuated by periods of grazing use (extensive within more or less degraded woodlands, more intensive within enclosures). Today and historic agricultural practices (see, for example, Latin agronomists or medieval treatises) shows no evidence of the use of calcareous amendments on under extensive grazing or even permanent grasslands.

| Parcel name / Afforestation since (rounded value) and confidence index (/10) | Site location & Discussion on afforestation time interval | Geohistorical dating arguments (A.D. dates) in chronological order from top to bottom |
| --- | --- | --- |
| $\mathbf{F_{22}}$ 22 years (10/10) | Small private wood North of Val-Saint Pierre hamlet (Aisne), afforestation (on previous fields) dating to 1999 AD based on owner’s declaration | Medieval strip field shape on Napoleon cadaster; not older than 1000 years BP in north France as they appear during *aratrum* replacement by the wheeled plough (Fossier, 1987; Sivery, 1990) |
| | | Field on plan drawn up in 1716 of the "chartreuse du val-Saint-Pierre" |
| | | Field on the Etat-Major map (1830) |
| | | Field on aerial photographs (1929, 1949, 1974, 1992), very young trees on 2001 photograph |
| | | Date of afforestation, 1999 AD, obtained by owner's interview |
| $\mathbf{F_{85}}$ 80 years (10/10) | Smalll private wood attached to Andigny forest ; afforestation about 80 years old due to the new presence of planted young trees on 1939 aerial photographs | Field on 1733 Regniecourt farm map (A.D. de l'Aisne - H665) |
| | | Field on the Etat-Major map (1826) |
| | | Field on Topographic IGN map 1922 type (survey in 1930) |
| | | Planted by young trees few on 1939 aerial photograph and forested on the next photographs |
| $\mathbf{F_{150BN}}$ 150 years (9/10) | Small private wood called « Buisson noir » on the edge of the Haye d’Aubenton forest. Medieval strip fields still cultivated in 1830 and 1850. Afforestation took place between 1870 and 1890. | Medieval strip field shape on Napoleon cadastre |
| | | Field on C. Masse & sons map (1734, Quarré 32 "Générale du hainaut") and the Etat-Major map (1830) |
| | | Field on Napoleon cadastre register (1826) |
| | | Field on the map Théâtre des Manoeuvres du 2ème Corps d'Armée en 1877 Mézières - Hirson (1850-1870) |
| | | Dendrochronological age of a large Quercus tree (1890) |
| | | Forested on the Rozoy-sur-serre 1922 type map (1930) and aerial photographs (1939 and later) |
| $\mathbf{F_{150MA}}$ 150 years (9/10) | Small private wood called « La Martinette » on the edge of the Haye d’Aubenton forest. Medieval strip fields still cultivated in 1830 and 1850. Afforestation took place between 1870 and 1890. | Medieval strip field shape on Napoleon cadastre |
| | | Field on C. Masse & sons map (1734, Quarré 32 "Générale du hainaut") and the Etat-Major map (1830) |
| | | Field on 1826 Napoleon cadastre register |
| | | Field on the map Théâtre des Manoeuvres du 2ème Corps d'Armée en 1877 Mézières - Hirson (1850-1870) |
| | | Dendrochronological age of a large Quercus tree 1890 |
| | | Forested on the Rozoy-sur-serre 1922 type map (1930) and aerial photographs (1939 and later) |
| $\mathbf{F_{200}}$ 200 years (6/10) | On the southern edge of the Compiègne Forest, in the commune of Morienval. Afforestation occurred between 1825 and 1828. However, this small woodland (1 ha) may have been omitted from 1825 and earlier cartographic surveys. There is therefore some uncertainty regarding its maximum age, as it could be older. | Medieval strip field shape on Napoleon cadaster and some associated ridges |
| | | No local private wood shown on 17th and 18th centuries maps (Plan et figure, arpentage et bornage de la forest royalle de Cuisse en 1673, BNF GE C-3189 ; Plans des forêts, bois et buissons du département de la grande maistrise des eaux et forests de l’Isle de France, Brie, Picardie, 1668, BNF GE DD-4728 ; Carte topographique de la Forest de Compiègne de 1736, BNF GE DD-2987 ; 863 ; Plan d’intendance de 1783, AD60 1Cp 188/1) |
| | | Field on the Etat-Major map (1825), no local private wood |
| | | Plot 88 recorded as wood/coppice from 1828 onwards according to the Napoleonic cadastral registers |
| | | Forested on Type 1922 map (1941-43), aerial photographs of 1937 and later |
| | | Few *Fagus sylv.* individuals of 150 to 200 years |
| $\mathbf{F_{600BC}}$ 600yrs (8/10) | Woodland established itself on a strip-field agricultural landscape (post-1000 AD). While it is not recorded in the 1439 census (which describes | Medieval strip field shape on Napoleon cadaster |
| | | Called “Tresfond des Damoiseaux” in a 1439 document « Dénombrement de la Terre de Bancigny » (ark:/12148/cb32877393t/date) |
| | | Called « Tresfond et bois des damoiseaux » dans le « Dénombrement du comté de Bancigny » de 1668 (https://gallica.bnf.fr/ark:/12148/bpt6k408881m/f158) |

| | | |
|---|---|---|
| | the countryside as devastated), it does appear in a 1668 census. It almost certainly developed following the abandonment of farmland during the Hundred Years' War (1339–1435), placing its origin | In the 1439 census, the l**ocal** commune of Plomion is reported to be in ruins. The territory was further devastated by war from the second half of the 15th century onwards (B. Doyen, 2003 thesis). Local lands reportedly became overgrown with woodland (***"enboschées"***) in the 14th and 15th centuries following the wars with the English. In 1550, the ***Livre de Foigny*** (fol. 1v) records that ***"les arbres y crurent jusqu’à hautes fustaye"*** [the trees grew there into high forest]. |
| | | *"Le Tresfond et bois des damoiseaux"* is a old toponym that subsequently disappeared and is no longer found, including in the Napoleonic cadastre. By contrast, the names *"Bois Monsieur"* (appearing after the French Revolution, when the title ***damoiseau*** fell out of use) and *"Bois Cappe"* (from the 17th century onwards, when the Cappe family owned it) are attested. Guillaume Cappe obtained the lease for the Cense de Bancigny in 1576 (AD02_41J17) |
| | | Forested on Cassini (1760) and Etat-Major maps (1830) |
| | | Forested on the Rozoy-sur-serre 1922 type map (1930) and aerial photographs (1939 and later) |
| $\mathbf{F_{600BSL}}$<br>600yrs (7.5/10) | Woodland established itself on a strip-field agricultural landscape (post-1000 AD). While it is not recorded in the 1439 AD census (which describes the countryside as devastated), it’s initial owner does appear in a 1653A**D** notarial deed and the the wood in a 1668 census. It almost certainly developed following the abandonment of farmland during the Hundred Years' War (1339–1435A**D**), placing its origin between 680 and 585 years ago (approx. 600 years ago). | Medieval strip field shape on Napoleon cadaster and some associated ridges |
| | | Wood absent from the “Dénombrement de la Terre de Bancigny » (feudal survey of the Lordship of Bancigny ; ark:/12148/cb32877393t/date) |
| | | In the 1439 *dénombrement* (feudal survey), the municipality is reported to be in ruins. In B. Doyen’s thesis (Doyen, 2003), Saint-Clément is still recorded as abandoned in 1656 as a result of local wars (AD02, G419). |
| | | The lord of Saint-Louis is recorded in a 1653 notarial deed from Vervins in connection with the municipality of Saint-Clément, as well as in the 1668 “*Dénombrement du comté de Bancigny”* (survey of the County of Bancigny). |
| | | Forested on Cassini (1760) and Etat-Major maps (1830) |
| | | Forested on the Rozoy-sur-serre 1922 type map (1930) and aerial photographs (1949 and later) |
| $\mathbf{F_{600VSP}}$<br>600yrs (8/10) | Woodland established itself on a strip-field agricultural landscape (post-1000 AD). Forested in a 1519 land survey. It almost certainly developed following the abandonment of farmland during the Hundred Years' War (1339–1435), placing its origin between 680 and 585 years ago (approx. 600 years ago). | Medieval strip field shape on Napoleon cadastre |
| | | Called « bois de la fosse Robe » as forested in a old (1519) land survey document (La Thiérache : Bulletin de la Société archéologique et historique de Vervins, 1892, T15, 173-174) |
| | | In the 1439 AD *dénombrement* (feudal survey), the municipality of Le Hoquet is reported to be in ruins; in the cartulary of Chaumont (fol. 116), the lands are recorded as abandoned around 1460, whereas they had never lain uncultivated before the Great Wars (testimonies of contemporary inhabitants). In an inquest dated 3 November 1520AD (AD02, *Archives de l’Empire, Domaine*, Series Q10 and Q11), it is stated that 'the plowmen dared neither hold nor till the land around the said places of Chaourse, Raineval, and the surrounding country, because the enemies often came raiding there,' and that “consequently, a large part of the lands had remained fallow”. |
| | | Forested on Vigneux village Napoleon cadastre register (1823) |
| | | Forested on the Etat-Major map (1830), and on the map Théâtre des Manoeuvres du 2ème Corps d'Armée en 1877 Mézières - Hirson (1850-1870) |
| | | Forested on all aerial photographs (1949 and later) |
| $\mathbf{F_{1600FDC}}$<br>1600 years (9/10) | An agricultural landscape until the second half of Roman Empire, the Compiègne forest massif is documented as woodland during the reign of Chlothar I in 561 AD. Forest expansion most likely occurred during the turmoil of the Late Roman Empire (Van Ossel, 1992), and had taken place by the early 5th century AD at the latest. | Visible on the Lidar DEM, numerous agricultural land parcel patterns whose use continued until the Late Roman Empire (Brasseur *et al.*, 2024; Buridant *et al.*, 2022) |
| | | Gallo-roman archaeological sites have been found in the Compiègne forest (roads, villae, building) some bear the patterns of abrupt abandonment (Abandoned coin hoards, traces of fire, and abandoned town ; DB Patriarche). |
| | | Cited as “Cotia silva” in 580 AD by Gregoire de Tours (Histoire des Francs, IV, 21) in the story of the fatal hunting party of Clotaire Ist in 561 AD. All subsequent texts describe this local area as a forest (Thèse Thuillier 2017). |
| | | The XVIe (1668 ; ark:/12148/cb40602189v) to XVIIIe century maps reveal no change of the local forest limits. |
| | | Forest on Etat-Major map and later map. |
| | | Forest on aerial photographs (from 1939 to actual) |
| $\mathbf{F_{1600AU}}$<br>1600 years (8/10) | An agricultural landscape until the second half of the Western Roman Empire, the Haye d’Aubenton forest massif is documented as woodland in a charter dated 1326 AD. The scarcity of available sources for the Early Middle Ages, combined with the absence of evidence of human occupation on our forest parcels during this period, suggests that afforestation most likely | Gallo-roman archaeological sites have been found in the Aubenton forest (road, buildings, farms, cremation graves) which may have been cultivated during antiquity (DB Patriarche) |
| | | Visible on the Lidar DEM, several agricultural land parcel patterns (linear) and villae |
| | | Is a defense forest of the French kingdom Marches in the Middle age (Doyen, 2000) |
| | | Citation of the "Haye d'Aubenton" in a old text (1326) inside the Cartulaire of Guise f°54 |
| | | Forested on the map of the « Evesché de Laon ou sont les Duché, et Pairrie de Laon, Balliages de Laon, et Ribemont, Eslections de Laon, et de Guise » (1656) |
| | | Forest surrounded by boundary ditch from 1669 |
| | | Forested on the C. Masse & sons map (1734, Quarré 32 "Générale du hainaut") and Cassini map (1750) |
| | | Forested on the Etat-Major map (1830) |

| | | |
|---|---|---|
| | occurred during the turmoil of the Late Roman Empire (Van Ossel, 1992), and had taken | Forested on aerial photographs (1939 and later) |
| $\mathbf{F_{1600SGB}}$ = Saint-Gobain-Coucy forest<br>1600 years (8.5/10) | An agricultural landscape until the second half of the Western Roman Empire, the Saint-Gobain forest massif is documented as woodland from the beginning of the Early Middle Ages. Forest expansion most likely occurred during the turmoil of the Late Roman Empire (Van Ossel, 1992), and had taken place by the early 5th century AD at the latest. | Visible on the Lidar DEM, numerous agricultural land parcel patterns whose use continued during the Roman Empire (Brasseur et al., 2024) |
| | | Gallo-roman archaeological sites have been found in the Saint-Gobain forest (road, buildings, villae) which may have been cultivated during antiquity (DB Patriarche). |
| | | Saint-Gobain was cited as a part of “Voas” forest in the early Middle Ages (*Acta Sanctorum, Vita Sancti Gobani*). Charles the Bald is said to have hunted in the woods of the Coucy forest in 863. |
| | | Foundation of the Abbey of Saint-Nicolas-aux-Bois in the heart of the Voas Forest around 1080 (*Livre de Foigny*, 1671, and charter of Enguerrand de Coucy; R. Duval, *Mémoires de la Société académique de Saint-Quentin*, vol. 12, 1893–96). |
| | | The XVIe (ark:/12148/cb40687433x), XVIIe (ark:/12148/cb40625426x), XVIIIe (Cassini) historic maps reveal the continuous presence of the main forest limits as well as local forest management plans. |
| | | Many areas of charcoal production visible on the Lidar DEM bear witness to charcoal production in the forest at the end of the Middle Ages and up to the 19th century (Buridant, 1999) |
| | | Forest on Etat-Major map and later map. |
| | | Forest on aerial photographs (from 1939 to actual) |
| $\mathbf{F_{1600VSP}}$<br>1600yrs (8/10) | Formerly an agrarian territory until the Roman period, the Val-Saint-Pierre forest massif is recorded as wooded in a cartulary charter dated 1207AD. The scarcity of available sources for the Early Middle Ages, combined with the absence of evidence of occupation on our forest parcels during this period, leads us to consider that afforestation occurred during the turmoil of the Late Roman Empire (Van Ossel, 1992), at the latest by the early fifth century AD | Gallo-roman archaeological sites have been found in the Val-saint Pierre forest (road, buildings, cremation graves, archaeological coin hoard) which may have been cultivated & inhabited during antiquity (DB Patriarche). |
| | | Visible on the Lidar DEM, microrelief evidencing rectilinear field systems, likely laid out with a measuring line (cord) as in the Gallo-Roman period and a gallo-roman road (positive relief 2m). |
| | | Forested in 1207 (*Haiam de Vineto*) after writting source (Petit Cartulaire de Chaourse A.N. LL1172) |
| | | Forested on the map of the Evesché de Laon ou sont les Duché, et Pairrie de Laon, Balliages de Laon, et Ribemont, Eslections de Laon, et de Guise (1656) |
| | | Forested on the Cassini map (1750) |
| | | Forested on the Etat-Major map (1830) |
| | | Forested on all aerial photographs (1949 and later) |
| $\mathbf{F_{2100BA}}$<br>2100 years (6.5/10) | Formerly an agrarian territory until the La Tène period, as evidenced by the latest agrarian colluvial (radiocarbon/14C dating). A vast local forest is documented from 995AD onwards. The scarcity of available sources for the Early Middle Ages, combined with the absence of evidence of occupation on our forest parcels from the Gallo-Roman to the medieval period, leads us to consider that afforestation occurred before Cesar’s roman invasion. | Locally very acid deep soil values ($pH_{water} < 4.3$ at 50cm depth) illustrating strong acidocomplexolysis evolution (Brasseur *et al.*, 2018; Langohr, 1986, 2010) on some parts of the forest |
| | | No agricultural land parcel patterns visible on Lidar DEM |
| | | No archeological sites registered or Gallo-Roman remains but a probable protohistoric enclosure visible in aerial photographs near the studied soils |
| | | Influx of colluvium from agricultural activity, partially filling-in the dry valley-type depressions inherited from the beginning of the Holocene. Upper colluvial deposits dated (charcoal AMS C14, Poznan) from 201 BC to 49 BC (prob. 90%) |
| | | 995 AD first mention of a vast forest extending to “Gurgunces” stream north of the Bois d’Arrouaise in a donation by Otto III (AD59 cathedral, cart. 1, piece 6 ter) |
| | | A large local forest affected by clearing activities which led to the establishment of a tithe on the clearings of Gourgouches (formerly Rejet de Beaulieu ; ark:/12148/cb34445737x) according to a charter, arbitration ruling of the abbots of Maroilles and Honnecourt by historian Michaux) in 1235 |
| | | Areas of charcoal production visible on the Lidar DEM bear witness to charcoal production in the forest at the end of the Middle Ages and up to the 19th century. |
| | | Forested on 1656 (map of the Evesché de Laon ou sont les Duché, et Pairrie de Laon, Balliages de Laon, et Ribemont, Eslections de Laon, et de Guise (1656)<br>) “Carte Thiérache 1673 des gouvernement de St Quentin, le Castelet, Guise, la Capelle, Ribémont, La Ferre, Han et partye de Péronne 1673 » and on a 1717 map (ark:/12148/cb40622478f) 1745 map « Carte dune parties des paroisses de la subdelegation de guise » by M. Derbcq (35792 notice of Armarium) |
| | | Forested on Etat-Major map and later maps despite partial clearing taking place in 1852 AD (Monog. Communale Oisy de 1883, AD02). |
| | | Forested on aerial photographs (1940 and later) |
| $\mathbf{F_{10000GZ}}$ | Small wood of Gouzeaucourt, part of which may have never been cultivated and marled. Traces of agricultural field systems (Roman?) are present | Very acid topsoil values ($3.9 < pH_{water} < 4.3$) illustrating strong acidocomplexolysis evolution (Brasseur *et al.*, 2018; Langohr, 1986, 2010) |
| | | No archeological sites locally |
| | | Visible on the Lidar DEM, microrelief of former land parcels systems (probably Gallo-Roman) within the territory of the Havrincourt wood. |

| | | |
|---|---|---|
| 10 000 years (5/10) | nearby but the strongly acidic local soils indicate that no marling occurred on our studied parcels (temporary use as a meadow?, orchard?, scrubland?, Leftover land?). An extensive woodland (Havrincourt Forest) later redeveloped; although Early Medieval sources are scarce. | The clearing ring associated with the village of Metz-en-Couture defined the surrounding woodlands, including that of Gouzeaucourt. This pattern suggests the presence of an extensive forest in the area when the village of Metz-en-Couture was established, whose earliest known mention dates back to 1243 **(***Dictionnaire topographique du département du Pas-de-Calais, Premier cartulaire d’Artois***,** item 59). The largest remaining wooded fragment is that of Havrincourt. |
| | | Around 1180, H. d'Oisy, Castellan of Cambrai, donated 20 ha of his woodlands within the territory of Havrincourt. |
| | | 1182: Mention of a woodland belonging to the commune of Gouzeaucourt, located between this commune and that of Trescault (***Monumenta Arroasiensia***, p. 626 [fol. 422]). |
| | | In the *Dictionnaire topographique du Pas-de-Calais*, the following archival mentions of the Havrincourt wood are recorded: "bois d’Havrincourt" in 1404 (Du Chesne, Maison de Béthune, p. 261), and "Les Haulxbois-les-Havraincourt" in 1519 (AD59, Chambre des Comptes). |
| | | Forested on XVIIe (1663, ark:/12148/cb406034517 ; 1699 map reference AD59 1H758), XVIIIe century plan (Atlas de Gouzeaucourt de 1742 AD59_7H37, Atlas de Trudaine, carte de Cassini) |
| | | Forested on Etat-Major map and later maps despite partial clearing taking place in the second half of XIXe century |
| | | Forested on aerial photographs (1940 and later) |
| $\mathbf{F_{10000FS}}$<br>10 000 years (8/10) | This part of the Sonian Forest has particularly acidic plateau soils that have preserved a microtopography of Late Glacial origin. Furthermore, we observe the absence of ancient cultivated field systems, the persistence of Neolithic ditches preserved further north, and archives documenting forestry use since the Late Middle Ages (charcoal kilns, maps from the 17th century onward). This body of evidence points toward the absence of cultivation and marling in the studied forest section. However, it is not possible to rule out extensive grazing or temporary grassland use. | Very acid topsoil values ($pH_{water} < 4$) illustrating strong acidocomplexolysis evolution (Brasseur *et al.*, 2018; Langohr, 1986, 2010) |
| | | No agricultural land parcel patterns visible on the Dutch part of Sonian Forest on Lidar DEM |
| | | Persistence of a pre-illuvial thermokarst microtopography after permafrost thaw (Langohr & Sanders, 1985; Velitchko & Morozova, 1976) and absence of subsequent disturbances (ex: plowing) to this microtopography (Langohr, 2020). This microtopography appears as microridges 60cm high and the surface is thought to be contemporaneous with the most recent loess deposits (Langohr, 2024) |
| | | Presence of a Middle Neolithic camp 1km to the north, whose defensive ditches are preserved, testifies to the minimal local topographical disturbances. |
| | | Hunting reserve for the Dukes of Brabant in the Late Middle Ages, it was also exploited for charcoal production, as evidenced by numerous charcoal-kilns |
| | | Study area remains within the forest boundaries on the $17^{th}$ to $19^{th}$ century maps (Van Werden / Sanderus map, 1659; Ferraris and Cogeur map, 1768–1770 ; Vandermaelen topographic map, 1845), as well as on subsequent maps and aerial photographs. |
| **Field** | Old medieval field north of Val-Saint-Pierre Hamlet. | Medieval strip field shape on Napoleon cadastre |
| | | Field on plan drawn up in 1716 of the "chartreuse du Val-Saint-Pierre" (AD02 – 6 Fi 605) |
| | | Field on the Etat-Major map (1830) and its revised version (1888) |
| | | Field on aerial photographs (1929, 1949, and later photographs) |

### Supporting References


Brasseur B, Allalou T, Chalumeau L, Gallet-Moron E, Buridant J. 2024. Age and origin of closed depressions in the Paris Basin: A majority of marl pits dug since the Neolithic period? *Geoderma* **444**: 116859. DOI: 10.1016/j.geoderma.2024.116859

Brasseur B, Spicher F, Lenoir J, Gallet-Moron E, Buridant J, Horen H. 2018. What deep-soil profiles can teach us on deep-time pH dynamics after land use change? *Land Degradation & Development* **29**: 2951–2961. DOI: 10.1002/ldr.3065

Buridant J. 1999. Les espaces forestiers Laonnois (début XVIIe-début XIXe siècle) hommes, environnement et paysages à l’époque pré-industrielle. Phd Thesis, Paris, Paris IV - Sorbonne

Buridant J, Brasseur B, Horen H, Gallet-Moron E, Decocq G. 2022. A Historical Ecology of the Compiègne Forest (N France). *Historical Ecology: Learning from the Past to Understand the Present and Forecast the Future of Ecosystems*. Wiley, 177–194

Fossier R. 1987. *La terre et les hommes en Picardie jusqu’à la fin du XIIIe siècle*. CRDP: Amiens

Langohr R. 2020. Settlement of the first farmers in the Belgian loess belt, the edaphic factor. *Soils as Records of Past and Present: From Soil Surveys to Archaeological Sites – Research Strategies for Interpreting Soil Characteristics*. Bruges, Belgium, 19–30

Langohr R. 2024. *Sonian Forest (Belgium), a unique heritage site for Earth Sciences, Archaeology and History.*

Langohr R, Sanders J. 1985. The Belgian Loess belt in the Last 20.000 Years: Evolution of Soils in the Zonien Forest. *Soils and Quaternary Landscape Evolution*. John Wiley & Sons, 359–371

Langohr R. 1986. La pédologie et l’évolution de l’utilisation des terres dans la région limoneuse de Belgique. *Hommes et Terres du Nord* **2**: 94–97. DOI: 10.3406/htn.1986.2044

Langohr R. 2010. Quelques facteurs édaphiques dans l’écosystème forêt de Soignes. *Forêt Wallonne* 3–14

Sivery G. 1990. *Terroirs & communautés rurales dans l’Europe Occidentale au Moyen Âge*. Presses Univ. Septentrion

Van Ossel P. 1992. *Établissements ruraux et l’occupation du sol dans le Nord de la Gaule (fin du IIIe siècle - Ve siècle).*

Velitchko AA, Morozova TD. 1976. Stages of development and palaeogeographical inheritance of the recent soils features in the center of the Russian plain. *CATENA* **3**: 169–189. DOI: 10.1016/0341-8162(76)90008-4

**Table S2**. Candidate keystone genera in ancient and recent networks, associated with their node roles and guild assignments.

| network | genus | guild | role | Zi | Pi | degree | betweenness |
|---|---|---|---|---|---|---|---|
| Ancient | Apiotrichum | Saprotroph | connector | 0.905 | 0.797 | 16 | 0.0692 |
| Ancient | Hyalodendriella | Saprotroph | connector | 0.905 | 0.727 | 11 | 0.0373 |
| Ancient | Lachnum | Saprotroph | connector | 1.47 | 0.81 | 11 | 0.0408 |
| Ancient | Tetracladium | Saprotroph | connector | 1.027 | 0.711 | 11 | 0.026 |
| Ancient | Apodus | Saprotroph | connector | 1.04 | 0.68 | 10 | 0.0304 |
| Ancient | GS16_gen_Incertae_sedis | Unassigned | connector | 0.253 | 0.79 | 9 | 0.0252 |
| Ancient | Mrakia | Saprotroph | connector | 0.609 | 0.79 | 9 | 0.023 |
| Ancient | Ramariopsis | Saprotroph | connector | 0.295 | 0.765 | 9 | 0.0242 |
| Ancient | Ramicandelaberales_gen_Incertae_sedis | Unassigned | connector | 1.593 | 0.716 | 9 | 0.0253 |
| Ancient | Xylaria | Saprotroph | connector | -0.252 | 0.765 | 9 | 0.0291 |
| Ancient | Marquandomyces | Unassigned | connector | 0.468 | 0.688 | 8 | 0.0284 |
| Ancient | Ovicillium | Other | connector | -0.863 | 0.812 | 8 | 0.0247 |
| Ancient | Rozellomycota_gen_Incertae_sedis | Unassigned | connector | -0.241 | 0.656 | 8 | 0.0208 |
| Ancient | Schizothecium | Saprotroph | connector | -0.09 | 0.781 | 8 | 0.0193 |
| Ancient | Trichosporiella | Saprotroph | connector | -0.09 | 0.75 | 8 | 0.0212 |
| Ancient | Betamyces | Saprotroph | connector | -0.804 | 0.776 | 7 | 0.0156 |
| Ancient | Genolevuria | Saprotroph | connector | -0.324 | 0.776 | 7 | 0.0209 |
| Ancient | Hypholoma | Saprotroph | connector | -0.152 | 0.735 | 7 | 0.0167 |
| Ancient | Lobulomycetales_gen_Incertae_sedis | Unassigned | connector | -0.241 | 0.735 | 7 | 0.012 |
| Ancient | Papiliotrema | Other | connector | 0.295 | 0.653 | 7 | 0.012 |
| Ancient | Rhizophydiaceae_gen_Incertae_sedis | Unassigned | connector | -0.552 | 0.694 | 7 | 0.0245 |
| Ancient | Xerocomellus | ECM | connector | -1.328 | 0.857 | 7 | 0.0167 |
| Ancient | Acremonium | Saprotroph | connector | 0.609 | 0.667 | 6 | 0.0137 |
| Ancient | Cephalotheca | Other | connector | -0.886 | 0.778 | 6 | 0.0124 |
| Ancient | Ceratobasidiaceae_gen_Incertae_sedis | Unassigned | connector | -1.42 | 0.833 | 6 | 0.015 |
| Ancient | Chytridiomycota_gen_Incertae_sedis | Unassigned | connector | -0.247 | 0.667 | 6 | 0.0085 |
| Ancient | Davidhawksworthia | Saprotroph | connector | -0.252 | 0.667 | 6 | 0.0132 |
| Ancient | Hebeloma | ECM | connector | -0.863 | 0.667 | 6 | 0.0092 |
| Ancient | Kurtzmanomyces | Saprotroph | connector | 0.62 | 0.667 | 6 | 0.0115 |
| Ancient | Neoacrodontium | Unassigned | connector | -0.552 | 0.778 | 6 | 0.014 |
| Ancient | Onygenales_gen_Incertae_sedis | Unassigned | connector | 0.253 | 0.667 | 6 | 0.0119 |
| Ancient | Podila | Unassigned | connector | -1.42 | 0.833 | 6 | 0.0155 |
| Ancient | Polyozellus | ECM | connector | -0.886 | 0.778 | 6 | 0.0128 |
| Ancient | Protomerulius | Saprotroph | connector | 0.455 | 0.667 | 6 | 0.0116 |
| Ancient | Rhodosporidiobolus | Saprotroph | connector | -0.252 | 0.667 | 6 | 0.0118 |
| Ancient | Sagenomella | Saprotroph | connector | 0.648 | 0.667 | 6 | 0.0182 |
| Ancient | Saitozyma | Saprotroph | connector | -0.822 | 0.778 | 6 | 0.0151 |
| Ancient | Sanchytrium | Other | connector | 0.609 | 0.667 | 6 | 0.0104 |
| Ancient | Scytalidium | Saprotroph | connector | 0.295 | 0.667 | 6 | 0.0134 |
| Ancient | Solicoccozyma | Saprotroph | connector | -0.247 | 0.667 | 6 | 0.0141 |
| Ancient | Tomentella | ECM | connector | -0.749 | 0.778 | 6 | 0.0125 |
| Ancient | Tremella | Other | connector | -0.552 | 0.722 | 6 | 0.0106 |
| Ancient | Umbelopsis | Saprotroph | connector | -0.649 | 0.722 | 6 | 0.0183 |
| Ancient | Branch03_gen_Incertae_sedis | Unassigned | connector | -0.59 | 0.72 | 5 | 0.0121 |
| Ancient | Camptobasidium | Saprotroph | connector | -0.552 | 0.72 | 5 | 0.0116 |
| Ancient | Ciborinia | Pathogen | connector | -1.575 | 0.72 | 5 | 0.009 |
| Ancient | Geminibasidium | Saprotroph | connector | -0.749 | 0.72 | 5 | 0.0082 |
| Ancient | Glomeromycota_gen_Incertae_sedis | Unassigned | connector | -0.56 | 0.72 | 5 | 0.012 |
| Ancient | Hypomyces | Other | connector | -0.552 | 0.64 | 5 | 0.008 |
| Ancient | Lophiotrema | Saprotroph | connector | -0.822 | 0.72 | 5 | 0.0086 |
| Ancient | Mastigobasidium | Other | connector | -0.406 | 0.72 | 5 | 0.0131 |
| Ancient | Meliniomyces | Endophyte | connector | -0.749 | 0.72 | 5 | 0.0109 |
| Ancient | Metacordyceps | Other | connector | -0.56 | 0.72 | 5 | 0.0131 |
| Ancient | Nectriopsis | Other | connector | -1.398 | 0.8 | 5 | 0.0073 |
| Ancient | Nigrograna | Other | connector | -0.822 | 0.72 | 5 | 0.0055 |
| Ancient | Ophiocordyceps | Other | connector | -0.863 | 0.64 | 5 | 0.0086 |
| Ancient | Venturia | Pathogen | connector | -0.863 | 0.72 | 5 | 0.0069 |
| Ancient | Brunneochlamydosporium | Saprotroph | connector | -0.822 | 0.625 | 4 | 0.0085 |
| Ancient | Candida | Saprotroph | connector | -1.575 | 0.75 | 4 | 0.0055 |
| Ancient | Cenococcum | ECM | connector | -0.822 | 0.625 | 4 | 0.0057 |
| Ancient | Cephalotrichum | Saprotroph | connector | -1.16 | 0.75 | 4 | 0.0046 |
| Ancient | Cladosporium | Saprotroph | connector | -0.804 | 0.625 | 4 | 0.0047 |
| Ancient | Cordyceps | Other | connector | -0.56 | 0.625 | 4 | 0.0072 |
| Ancient | Craterellus | ECM | connector | -0.749 | 0.625 | 4 | 0.0087 |
| Ancient | Entomortierella | Unassigned | connector | -0.822 | 0.625 | 4 | 0.0033 |
| Ancient | Fusicolla | Other | connector | -1.16 | 0.75 | 4 | 0.0073 |
| Ancient | Ganoderma | Pathogen | connector | -0.552 | 0.625 | 4 | 0.0047 |
| Ancient | Glomeraceae_gen_Incertae_sedis | Unassigned | connector | -1.367 | 0.75 | 4 | 0.0073 |
| Ancient | Hyaloscyphaceae_gen_Incertae_sedis | Unassigned | connector | -0.863 | 0.625 | 4 | 0.0041 |
| Ancient | Hymenoscyphus | Saprotroph | connector | -0.804 | 0.625 | 4 | 0.006 |
| Ancient | Kickxellomycota_gen_Incertae_sedis | Unassigned | connector | -0.354 | 0.625 | 4 | 0.0042 |
| Ancient | Lachnellula | Saprotroph | connector | -0.59 | 0.625 | 4 | 0.004 |
| Ancient | Lactarius | ECM | connector | -1.207 | 0.75 | 4 | 0.0077 |
| Ancient | Microbotryomycetes_gen_Incertae_sedis | Unassigned | connector | -1.476 | 0.625 | 4 | 0.007 |

| | | | | | | | |
|---|---|---|---|---|---|---|---|
| Ancient | Mortierellaceae_gen_Incertae_sedis | Unassigned | connector | -1.476 | 0.75 | 4 | 0.0043 |
| Ancient | Myrmecridium | Saprotroph | connector | -0.749 | 0.625 | 4 | 0.007 |
| Ancient | Neocucurbitaria | Saprotroph | connector | -0.863 | 0.625 | 4 | 0.0034 |
| Ancient | Oidiodendron | Saprotroph | connector | -0.749 | 0.625 | 4 | 0.0081 |
| Ancient | Orbiliales_gen_Incertae_sedis | Unassigned | connector | -0.649 | 0.625 | 4 | 0.0056 |
| Ancient | Pachyphlodes | ECM | connector | -0.354 | 0.625 | 4 | 0.0041 |
| Ancient | Papiliomyces | Unassigned | connector | -1.367 | 0.75 | 4 | 0.0033 |
| Ancient | Peniophora | Saprotroph | connector | -0.354 | 0.625 | 4 | 0.0048 |
| Ancient | Phallus | Saprotroph | connector | -0.886 | 0.625 | 4 | 0.0038 |
| Ancient | Phialocephala | Saprotroph | connector | -0.886 | 0.625 | 4 | 0.0052 |
| Ancient | Pleomassariaceae_gen_Incertae_sedis | Unassigned | connector | -0.863 | 0.625 | 4 | 0.0038 |
| Ancient | Rhizophydiales_gen_Incertae_sedis | Unassigned | connector | -1.296 | 0.75 | 4 | 0.0088 |
| Ancient | Rhizophydium | Other | connector | -0.552 | 0.625 | 4 | 0.0074 |
| Ancient | Sepedonium | Other | connector | -0.552 | 0.625 | 4 | 0.0064 |
| Ancient | Syzygospora | Other | connector | -0.552 | 0.625 | 4 | 0.0065 |
| Ancient | Tyroliella | Unassigned | connector | -0.406 | 0.625 | 4 | 0.0052 |
| Ancient | Anthopsis | Saprotroph | connector | -1.345 | 0.667 | 3 | 0.0032 |
| Ancient | Endogonales_gen_Incertae_sedis | Unassigned | connector | -1.476 | 0.667 | 3 | 0.0028 |
| Ancient | Entoloma | Saprotroph | connector | -1.16 | 0.667 | 3 | 0.0038 |
| Ancient | Mortierella | Saprotroph | connector | -1.42 | 0.667 | 3 | 0.0072 |
| Ancient | Pochonia | Other | connector | -1.296 | 0.667 | 3 | 0.0057 |
| Ancient | Pyxidiophorales_gen_Incertae_sedis | Unassigned | connector | -2.024 | 0.667 | 3 | 0.0021 |
| Ancient | Sporidiobolales_gen_Incertae_sedis | Unassigned | connector | -1.575 | 0.667 | 3 | 0.0027 |
| Ancient | Thelephora | ECM | connector | -1.16 | 0.667 | 3 | 0.0021 |
| Ancient | Xenasmatella | Saprotroph | connector | -1.345 | 0.667 | 3 | 0.0027 |
| Ancient | Slooffia | Saprotroph | module hub | 2.702 | 0.592 | 13 | 0.0552 |
| Ancient | Xenodidymella | Saprotroph | module hub | 2.632 | 0.592 | 13 | 0.0407 |
| Ancient | Coralloidiomyces | Saprotroph | module hub | 2.702 | 0.528 | 12 | 0.0352 |
| Ancient | Sordariomycetes_gen_Incertae_sedis | Unassigned | module hub | 3.424 | 0.417 | 12 | 0.0303 |
| Ancient | Naevala | Pathogen | module hub | 2.806 | 0.34 | 10 | 0.021 |
| Ancient | Chaetasbolisia | Saprotroph | module hub | 2.573 | 0.198 | 9 | 0.0178 |
| Ancient | Exophiala | Other | network hub | 2.632 | 0.633 | 14 | 0.0418 |
| Recent | Keithomyces | Unassigned | connector | 1.75 | 0.643 | 14 | 0.0324 |
| Recent | Ramicandelaberales_gen_Incertae_sedis | Unassigned | connector | 2.267 | 0.663 | 13 | 0.026 |
| Recent | Talaromyces | Saprotroph | connector | 2.379 | 0.651 | 13 | 0.0363 |
| Recent | Genea | ECM | connector | -0.421 | 0.778 | 12 | 0.0264 |
| Recent | Geomyces | Saprotroph | connector | 1.525 | 0.694 | 12 | 0.017 |
| Recent | GS07_gen_Incertae_sedis | Unassigned | connector | -0.108 | 0.75 | 12 | 0.0177 |
| Recent | Umbelopsis | Saprotroph | connector | 2.342 | 0.653 | 12 | 0.0169 |
| Recent | Aspergillus | Saprotroph | connector | 0.144 | 0.777 | 11 | 0.0178 |
| Recent | Branch03_gen_Incertae_sedis | Unassigned | connector | 0.206 | 0.661 | 11 | 0.027 |
| Recent | GS16_gen_Incertae_sedis | Unassigned | connector | 1.104 | 0.711 | 11 | 0.0184 |
| Recent | Heterosphaeria | Saprotroph | connector | 1.323 | 0.76 | 11 | 0.0258 |
| Recent | Laetinaevia | Saprotroph | connector | 1.323 | 0.711 | 11 | 0.0293 |
| Recent | Syzygospora | Other | connector | 1.467 | 0.711 | 11 | 0.0154 |
| Recent | Amicodisca | Saprotroph | connector | -0.108 | 0.66 | 10 | 0.016 |
| Recent | Apodus | Saprotroph | connector | 0.764 | 0.76 | 10 | 0.0168 |
| Recent | Aureobasidium | Other | connector | 0.049 | 0.72 | 10 | 0.0221 |
| Recent | Cercophora | Saprotroph | connector | 1.323 | 0.66 | 10 | 0.011 |
| Recent | Coprinellus | Saprotroph | connector | 0.144 | 0.72 | 10 | 0.0229 |
| Recent | Cylindrosympodium | Pathogen | connector | 1.719 | 0.7 | 10 | 0.0173 |
| Recent | Hebeloma | ECM | connector | -0.06 | 0.76 | 10 | 0.0172 |
| Recent | Inocybe | ECM | connector | 1.525 | 0.68 | 10 | 0.0188 |
| Recent | Mariannaea | Saprotroph | connector | -0.108 | 0.7 | 10 | 0.0158 |
| Recent | Pleuroascus | Saprotroph | connector | -0.421 | 0.72 | 10 | 0.0205 |
| Recent | Pseudeurotium | Saprotroph | connector | 0.144 | 0.74 | 10 | 0.0206 |
| Recent | Rozellomycota_gen_Incertae_sedis | Unassigned | connector | 0.935 | 0.72 | 10 | 0.0154 |
| Recent | Cudoniella | Saprotroph | connector | 1.12 | 0.642 | 9 | 0.0153 |
| Recent | Dioszegia | Saprotroph | connector | 0.126 | 0.691 | 9 | 0.021 |
| Recent | Glutinomyces | Endophyte | connector | 0.522 | 0.716 | 9 | 0.0195 |
| Recent | Hymenochaetales_gen_Incertae_sedis | Unassigned | connector | 0.144 | 0.691 | 9 | 0.0125 |
| Recent | Leptobacillium | Other | connector | -0.421 | 0.716 | 9 | 0.0142 |
| Recent | Pezizellaster | Unassigned | connector | 0.764 | 0.741 | 9 | 0.023 |
| Recent | Tolypocladium | Other | connector | 0 | 0.716 | 9 | 0.0134 |
| Recent | Cladosporium | Saprotroph | connector | 0.935 | 0.656 | 8 | 0.0108 |
| Recent | Coralloidiomyces | Saprotroph | connector | 1.323 | 0.656 | 8 | 0.0161 |
| Recent | Flagellospora | Saprotroph | connector | -0.46 | 0.812 | 8 | 0.0111 |
| Recent | Gamsia | Saprotroph | connector | -0.456 | 0.75 | 8 | 0.0149 |
| Recent | Humicola | Saprotroph | connector | 0.06 | 0.75 | 8 | 0.0143 |
| Recent | Hypoxylon | Saprotroph | connector | -0.109 | 0.75 | 8 | 0.0129 |
| Recent | Leccinum | ECM | connector | 0.884 | 0.625 | 8 | 0.0092 |
| Recent | Papiliomyces | Unassigned | connector | 0.491 | 0.656 | 8 | 0.0083 |
| Recent | Pochonia | Other | connector | -0.734 | 0.75 | 8 | 0.0103 |
| Recent | Podospora | Saprotroph | connector | 0.126 | 0.625 | 8 | 0.0115 |
| Recent | Schizothecium | Saprotroph | connector | -0.362 | 0.75 | 8 | 0.0093 |
| Recent | Sporidiobolaceae_gen_Incertae_sedis | Unassigned | connector | 0.126 | 0.656 | 8 | 0.017 |

| | | | | | | | |
|---|---|---|---|---|---|---|---|
| Recent | Tuber | ECM | connector | 0.491 | 0.688 | 8 | 0.0134 |
| Recent | Alfoldia | Endophyte | connector | -0.456 | 0.735 | 7 | 0.0114 |
| Recent | Cistella | Saprotroph | connector | -0.362 | 0.735 | 7 | 0.0091 |
| Recent | Coniochaeta | Saprotroph | connector | -0.85 | 0.816 | 7 | 0.0095 |
| Recent | Glomeraceae_gen_Incertae_sedis | Unassigned | connector | 0.06 | 0.653 | 7 | 0.0098 |
| Recent | Gyoerffyella | Saprotroph | connector | -0.642 | 0.694 | 7 | 0.0118 |
| Recent | Hyalodendriella | Saprotroph | connector | -0.734 | 0.735 | 7 | 0.0101 |
| Recent | Leucopenicillifer | Unassigned | connector | -0.85 | 0.735 | 7 | 0.0102 |
| Recent | Pleosporales_gen_Incertae_sedis | Unassigned | connector | -0.109 | 0.735 | 7 | 0.0098 |
| Recent | Russula | ECM | connector | 0 | 0.694 | 7 | 0.0078 |
| Recent | Solicoccozyma | Saprotroph | connector | 0.06 | 0.735 | 7 | 0.0111 |
| Recent | Xenasmatella | Saprotroph | connector | 0.06 | 0.694 | 7 | 0.0136 |
| Recent | Xylaria | Saprotroph | connector | -0.734 | 0.694 | 7 | 0.0117 |
| Recent | Archaeorhizomycetales_gen_Incertae_sedis | Unassigned | connector | -0.138 | 0.667 | 6 | 0.0064 |
| Recent | Calocera | Saprotroph | connector | -0.362 | 0.667 | 6 | 0.0059 |
| Recent | Capnodiales_gen_Incertae_sedis | Unassigned | connector | -0.46 | 0.667 | 6 | 0.0078 |
| Recent | Cephalotrichum | Saprotroph | connector | -0.734 | 0.667 | 6 | 0.0074 |
| Recent | Coprinopsis | Saprotroph | connector | 0.431 | 0.667 | 6 | 0.0081 |
| Recent | Metapochonia | Other | connector | 0 | 0.667 | 6 | 0.0085 |
| Recent | Mortierella | Saprotroph | connector | -0.642 | 0.722 | 6 | 0.0102 |
| Recent | Mortierellales_gen_Incertae_sedis | Unassigned | connector | -0.85 | 0.778 | 6 | 0.0081 |
| Recent | Preussia | Saprotroph | connector | -0.109 | 0.667 | 6 | 0.0066 |
| Recent | Pyxidiophorales_gen_Incertae_sedis | Unassigned | connector | -0.06 | 0.667 | 6 | 0.0073 |
| Recent | Sanchytrium | Other | connector | -0.786 | 0.722 | 6 | 0.0106 |
| Recent | Scytalidium | Saprotroph | connector | -0.456 | 0.667 | 6 | 0.0063 |
| Recent | Chionosphaeraceae_gen_Incertae_sedis | Unassigned | connector | -0.642 | 0.72 | 5 | 0.007 |
| Recent | Chloridium | Saprotroph | connector | -0.46 | 0.72 | 5 | 0.0054 |
| Recent | Cryptosporiopsis | Saprotroph | connector | -0.767 | 0.64 | 5 | 0.0044 |
| Recent | Cyanoboletus | ECM | connector | -0.643 | 0.72 | 5 | 0.0063 |
| Recent | Geminibasidium | Saprotroph | connector | -1.057 | 0.72 | 5 | 0.0037 |
| Recent | Lachnellula | Saprotroph | connector | -1.621 | 0.8 | 5 | 0.0068 |
| Recent | Lycoperdon | Saprotroph | connector | -0.926 | 0.72 | 5 | 0.0043 |
| Recent | Meliniomyces | Endophyte | connector | -1.224 | 0.8 | 5 | 0.0056 |
| Recent | Mycoarthris | Saprotroph | connector | -0.767 | 0.72 | 5 | 0.0064 |
| Recent | Oliveonia | Saprotroph | connector | -0.643 | 0.72 | 5 | 0.007 |
| Recent | Papiliotrema | Other | connector | -0.935 | 0.72 | 5 | 0.0044 |
| Recent | Phallus | Saprotroph | connector | -0.46 | 0.72 | 5 | 0.0052 |
| Recent | Phialocephala | Saprotroph | connector | -1.224 | 0.8 | 5 | 0.0057 |
| Recent | Rhizodermea | Endophyte | connector | -0.642 | 0.64 | 5 | 0.0051 |
| Recent | Saccharomycetales_gen_Incertae_sedis | Unassigned | connector | -0.642 | 0.72 | 5 | 0.0083 |
| Recent | Sagenomella | Saprotroph | connector | -0.643 | 0.64 | 5 | 0.0047 |
| Recent | Vishniacozyma | Saprotroph | connector | -0.642 | 0.72 | 5 | 0.0061 |
| Recent | Alternaria | Pathogen | connector | -0.926 | 0.625 | 4 | 0.0028 |
| Recent | Armillaria | Saprotroph | connector | -0.786 | 0.625 | 4 | 0.0037 |
| Recent | Brunneochlamydosporium | Saprotroph | connector | -0.786 | 0.625 | 4 | 0.0039 |
| Recent | Cadophora | Saprotroph | connector | -0.643 | 0.625 | 4 | 0.0033 |
| Recent | Candida | Saprotroph | connector | -1.047 | 0.625 | 4 | 0.0028 |
| Recent | Cortinarius | ECM | connector | -0.926 | 0.625 | 4 | 0.0042 |
| Recent | Drechslerella | Other | connector | -1.397 | 0.625 | 4 | 0.0029 |
| Recent | Endogonales_gen_Incertae_sedis | Unassigned | connector | -0.767 | 0.625 | 4 | 0.0025 |
| Recent | Fusicolla | Other | connector | -0.643 | 0.625 | 4 | 0.0012 |
| Recent | Genolevuria | Saprotroph | connector | -0.767 | 0.625 | 4 | 0.0048 |
| Recent | Geotrichum | Saprotroph | connector | -1.047 | 0.625 | 4 | 0.0043 |
| Recent | Hymenogaster | ECM | connector | -0.786 | 0.625 | 4 | 0.0018 |
| Recent | Maasoglossum | Saprotroph | connector | -0.926 | 0.625 | 4 | 0.0048 |
| Recent | Malassezia | Saprotroph | connector | -0.46 | 0.625 | 4 | 0.0029 |
| Recent | Nemania | Saprotroph | connector | -0.767 | 0.625 | 4 | 0.0063 |
| Recent | Neoacrodontium | Unassigned | connector | -1.047 | 0.625 | 4 | 0.0041 |
| Recent | Penicillium | Saprotroph | connector | -1.224 | 0.75 | 4 | 0.0042 |
| Recent | Piskurozyma | Saprotroph | connector | -0.46 | 0.625 | 4 | 0.0058 |
| Recent | Psathyrella | Saprotroph | connector | -1.397 | 0.625 | 4 | 0.0032 |
| Recent | Rhizophydium | Other | connector | -0.46 | 0.625 | 4 | 0.0043 |
| Recent | Spizellomycetales_gen_Incertae_sedis | Unassigned | connector | -0.643 | 0.625 | 4 | 0.0026 |
| Recent | Spumatoria | Saprotroph | connector | -1.057 | 0.625 | 4 | 0.0027 |
| Recent | Tomentella | ECM | connector | -1.346 | 0.75 | 4 | 0.0037 |
| Recent | Trechispora | Saprotroph | connector | -1.057 | 0.625 | 4 | 0.0042 |
| Recent | Chytridiomycota_gen_Incertae_sedis | Unassigned | connector | -1.397 | 0.667 | 3 | 0.002 |
| Recent | Cladophialophora | Saprotroph | connector | -1.352 | 0.667 | 3 | 0.002 |
| Recent | Dissophora | Saprotroph | connector | -1.352 | 0.667 | 3 | 0.0016 |
| Recent | Hymenoscyphus | Saprotroph | connector | -1.346 | 0.667 | 3 | 0.0021 |
| Recent | Leuconeurospora | Saprotroph | connector | -1.397 | 0.667 | 3 | 0.0033 |
| Recent | Linnemannia | Unassigned | connector | -1.224 | 0.667 | 3 | 0.0023 |
| Recent | Microbotryales_gen_Incertae_sedis | Unassigned | connector | -1.397 | 0.667 | 3 | 0.0017 |
| Recent | Neocucurbitaria | Saprotroph | connector | -1.397 | 0.667 | 3 | 0.0034 |
| Recent | Thyridium | Saprotroph | connector | -1.352 | 0.667 | 3 | 0.0034 |
| Recent | Trichoderma | Other | connector | -1.346 | 0.667 | 3 | 0.002 |

| | | | | | | | |
|---|---|---|---|---|---|---|---|
| Recent | Volutella | Pathogen | connector | -1.352 | 0.667 | 3 | 0.002 |
| Recent | Marquandomyces | Unassigned | module hub | 4.276 | 0.095 | 20 | 0.0299 |
| Recent | Coleophoma | Pathogen | module hub | 2.566 | 0.561 | 14 | 0.0368 |
| Recent | GS15_gen_Incertae_sedis | Unassigned | module hub | 2.546 | 0.32 | 10 | 0.0134 |
| Recent | Kriegeriales_gen_Incertae_sedis | Unassigned | module hub | 2.873 | 0.346 | 9 | 0.0176 |

**Table S3. Fungal species reported as edible or conditionally edible detected in the soil mycobiota.** ASVs resolved to species level and matched to the edibility classification of Li *et al.* (2021), restricted to species reported as edible (E1) or edible under conditions (E2). Columns give the assigned genus, the final edibility status (FES; E1, confirmed edible; E2, edible under conditions), the total reads assigned across the 90 samples, the share of the edibility-assigned read pool (%), the number of ASVs collapsing to the species, and the mean relative abundance (% of community reads) at each afforestation age. Species are ordered by total reads.

| Species | Genus | FES | Total reads | % pool | n ASV | Field | 22 | 85 | 150 | 200 | 600 | 1600 | 2100 | 10000 |
|---|---|---|---|---|---|---|---|---|---|---|---|---|---|---|
| *Russula ionochlora* | Russula | E1 | 302169 | 13.980 | 37 | 0.355 | 0.008 | 0.078 | 0.049 | 5.405 | 1.407 | 0.851 | 1.245 | 2.205 |
| *Russula cyanoxantha* | Russula | E1 | 259069 | 11.986 | 15 | 0.065 | 0.031 | 0.027 | 0.749 | 1.157 | 0.307 | 3.746 | 0.012 | 2.515 |
| *Russula puellaris* | Russula | E1 | 237672 | 10.996 | 13 | 0.014 | 0.015 | 0.030 | 0.061 | 0.013 | 0.033 | 2.298 | 0.022 | 6.655 |
| *Russula rosea* | Russula | E2 | 208167 | 9.631 | 6 | 0.002 | 0.001 | 0.021 | 0.024 | 0.000 | 0.017 | 0.081 | 0.017 | 5.281 |
| *Russula parazurea* | Russula | E1 | 136807 | 6.329 | 16 | 0.032 | 0.013 | 0.008 | 0.013 | 0.032 | 0.888 | 1.703 | 0.016 | 0.248 |
| *Russula ochroleuca* | Russula | E2 | 134957 | 6.244 | 5 | 0.024 | 0.014 | 0.022 | 0.504 | 0.029 | 0.443 | 0.707 | 0.033 | 3.461 |
| *Phallus impudicus* | Phallus | E2 | 91007 | 4.210 | 5 | 0.117 | 0.189 | 0.903 | 0.931 | 0.390 | 0.727 | 0.468 | 0.444 | 0.178 |
| *Russula atropurpurea* | Russula | E1 | 86210 | 3.989 | 10 | 0.014 | 0.094 | 0.010 | 2.170 | 0.000 | 0.234 | 0.467 | 0.003 | 0.009 |
| *Russula violeipes* | Russula | E1 | 85731 | 3.966 | 10 | 0.034 | 0.007 | 0.021 | 0.012 | 0.002 | 0.008 | 0.443 | 1.056 | 2.771 |
| *Xerocomellus porosporus* | Xerocomellus | E1 | 65971 | 3.052 | 14 | 0.018 | 0.001 | 0.103 | 0.006 | 0.017 | 0.914 | 0.083 | 0.006 | 0.011 |
| *Russula fellea* | Russula | E1 | 65509 | 3.031 | 5 | 0.036 | 0.006 | 0.000 | 0.006 | 0.015 | 0.011 | 0.859 | 0.004 | 0.662 |
| *Russula risigallina* | Russula | E1 | 48953 | 2.265 | 9 | 0.044 | 0.005 | 0.005 | 0.007 | 2.513 | 0.008 | 0.181 | 0.003 | 0.017 |
| *Amanita submembranacea* | Amanita | E2 | 48761 | 2.256 | 2 | 0.000 | 0.007 | 0.000 | 0.002 | 0.009 | 0.021 | 0.007 | 1.472 | 0.004 |
| *Lactarius quietus* | Lactarius | E2 | 46050 | 2.131 | 6 | 0.017 | 0.001 | 0.012 | 0.003 | 0.010 | 0.211 | 0.265 | 0.207 | 0.970 |
| *Clavulina amethystina* | Clavulina | E1 | 44777 | 2.072 | 7 | 0.020 | 0.002 | 0.474 | 0.009 | 0.778 | 0.065 | 0.248 | 0.123 | 0.409 |
| *Clavulina cinerea* | Clavulina | E1 | 44035 | 2.037 | 15 | 0.000 | 0.005 | 1.348 | 0.248 | 0.000 | 0.961 | 0.033 | 0.003 | 0.011 |
| *Cyanoboletus pulverulentus* | Cyanoboletus | E1 | 40281 | 1.864 | 2 | 0.000 | 0.000 | 0.007 | 0.011 | 0.000 | 0.008 | 0.001 | 0.116 | 1.025 |
| *Craterellus tubaeformis* | Craterellus | E1 | 33897 | 1.568 | 1 | 0.032 | 0.000 | 0.007 | 0.007 | 0.000 | 0.001 | 0.002 | 0.005 | 2.648 |
| *Coprinellus micaceus* | Coprinellus | E2 | 22624 | 1.047 | 19 | 0.007 | 0.055 | 0.635 | 0.317 | 0.003 | 0.052 | 0.084 | 0.002 | 0.003 |
| *Russula grisea* | Russula | E1 | 22164 | 1.025 | 7 | 0.014 | 0.008 | 0.015 | 0.002 | 0.000 | 0.001 | 0.001 | 1.889 | 0.005 |
| *Pholiota gummosa* | Pholiota | E1 | 15946 | 0.738 | 5 | 0.001 | 2.260 | 0.005 | 0.029 | 0.003 | 0.003 | 0.005 | 0.001 | 0.000 |
| *Sebacina incrustans* | Sebacina | E1 | 12154 | 0.562 | 11 | 0.002 | 0.005 | 0.958 | 0.013 | 0.000 | 0.001 | 0.063 | 0.002 | 0.001 |
| *Tuber maculatum* | Tuber | E1 | 9544 | 0.442 | 1 | 0.000 | 0.004 | 1.098 | 0.002 | 0.000 | 0.001 | 0.001 | 0.001 | 0.001 |
| *Amanita rubescens* | Amanita | E2 | 9415 | 0.436 | 3 | 0.001 | 0.000 | 0.001 | 0.001 | 0.007 | 0.001 | 0.030 | 0.402 | 0.083 |
| *Lycoperdon perlatum* | Lycoperdon | E2 | 8866 | 0.410 | 9 | 0.004 | 0.000 | 0.000 | 0.002 | 0.003 | 0.063 | 0.182 | 0.005 | 0.007 |
| *Russula densifolia* | Russula | E2 | 7263 | 0.336 | 4 | 0.000 | 0.001 | 0.000 | 0.000 | 0.000 | 0.048 | 0.001 | 0.000 | 0.576 |
| *Xerocomellus pruinatus* | Xerocomellus | E1 | 6865 | 0.318 | 4 | 0.000 | 0.000 | 0.000 | 0.000 | 0.235 | 0.000 | 0.090 | 0.000 | 0.053 |
| *Armillaria borealis* | Armillaria | E1 | 6505 | 0.301 | 21 | 0.000 | 0.006 | 0.023 | 0.052 | 0.008 | 0.067 | 0.027 | 0.001 | 0.008 |
| *Scleroderma citrinum* | Scleroderma | E2 | 6414 | 0.297 | 1 | 0.001 | 0.000 | 0.000 | 0.001 | 0.000 | 0.144 | 0.002 | 0.000 | 0.022 |
| *Amanita fulva* | Amanita | E2 | 4682 | 0.217 | 1 | 0.006 | 0.000 | 0.001 | 0.001 | 0.000 | 0.000 | 0.017 | 0.001 | 0.284 |
| *Lactarius serifluus* | Lactarius | E1 | 4282 | 0.198 | 5 | 0.000 | 0.000 | 0.000 | 0.000 | 0.000 | 0.103 | 0.001 | 0.000 | 0.000 |
| *Lactarius subdulcis* | Lactarius | E2 | 4242 | 0.196 | 3 | 0.000 | 0.000 | 0.000 | 0.027 | 0.009 | 0.020 | 0.056 | 0.000 | 0.000 |
| *Russula virescens* | Russula | E1 | 4224 | 0.195 | 1 | 0.000 | 0.000 | 0.000 | 0.000 | 0.001 | 0.000 | 0.074 | 0.000 | 0.000 |
| *Russula graveolens* | Russula | E1 | 3999 | 0.185 | 5 | 0.000 | 0.000 | 0.002 | 0.000 | 0.000 | 0.000 | 0.076 | 0.000 | 0.000 |
| *Lycoperdon pratense* | Lycoperdon | E2 | 3229 | 0.149 | 2 | 0.000 | 0.511 | 0.000 | 0.000 | 0.000 | 0.000 | 0.001 | 0.000 | 0.000 |
| *Xerocomellus cisalpinus* | Xerocomellus | E1 | 3118 | 0.144 | 14 | 0.000 | 0.000 | 0.000 | 0.002 | 0.076 | 0.002 | 0.012 | 0.060 | 0.010 |
| *Hydnotrya tulasnei* | Hydnotrya | E1 | 2980 | 0.138 | 7 | 0.000 | 0.002 | 0.003 | 0.001 | 0.039 | 0.003 | 0.040 | 0.004 | 0.007 |
| *Russula lilacea* | Russula | E1 | 2904 | 0.134 | 2 | 0.000 | 0.000 | 0.000 | 0.000 | 0.000 | 0.046 | 0.013 | 0.000 | 0.000 |
| *Russula melitodes* | Russula | E1 | 2251 | 0.104 | 1 | 0.000 | 0.000 | 0.000 | 0.000 | 0.000 | 0.000 | 0.045 | 0.000 | 0.000 |
| *Lactarius pyrogalus* | Lactarius | E1 | 2167 | 0.100 | 2 | 0.001 | 0.000 | 0.232 | 0.006 | 0.000 | 0.001 | 0.000 | 0.000 | 0.000 |
| *Xerocomellus chrysenteron* | Xerocomellus | E1 | 2072 | 0.096 | 8 | 0.000 | 0.000 | 0.000 | 0.005 | 0.000 | 0.029 | 0.027 | 0.000 | 0.002 |
| *Clavulina rugosa* | Clavulina | E1 | 1933 | 0.089 | 2 | 0.000 | 0.000 | 0.000 | 0.024 | 0.000 | 0.000 | 0.029 | 0.000 | 0.000 |
| *Imleria badia (was Boletus badius)* | Imleria | E2 | 1723 | 0.080 | 2 | 0.002 | 0.000 | 0.000 | 0.000 | 0.000 | 0.001 | 0.020 | 0.003 | 0.014 |
| *Armillaria mellea* | Armillaria | E2 | 1139 | 0.053 | 10 | 0.001 | 0.008 | 0.005 | 0.010 | 0.000 | 0.011 | 0.005 | 0.002 | 0.000 |
| *Lactarius controversus* | Lactarius | E1 | 955 | 0.044 | 3 | 0.000 | 0.000 | 0.178 | 0.001 | 0.000 | 0.000 | 0.000 | 0.000 | 0.000 |
| *Clavulinopsis laeticolor* | Clavulinopsis | E1 | 765 | 0.035 | 1 | 0.000 | 0.000 | 0.081 | 0.000 | 0.000 | 0.000 | 0.000 | 0.000 | 0.000 |
| *Elaphomyces muricatus* | Elaphomyces | E2 | 685 | 0.032 | 3 | 0.000 | 0.000 | 0.000 | 0.000 | 0.000 | 0.008 | 0.001 | 0.000 | 0.025 |
| *Trametes versicolor* | Trametes | E2 | 439 | 0.020 | 4 | 0.004 | 0.000 | 0.000 | 0.018 | 0.000 | 0.000 | 0.000 | 0.001 | 0.003 |
| *Infundibulicybe geotropa* | Infundibulicybe | E2 | 399 | 0.018 | 1 | 0.000 | 0.000 | 0.042 | 0.000 | 0.000 | 0.000 | 0.000 | 0.000 | 0.000 |
| *Laccaria bicolor* | Laccaria | E1 | 390 | 0.018 | 1 | 0.000 | 0.000 | 0.052 | 0.000 | 0.000 | 0.000 | 0.001 | 0.000 | 0.000 |
| *Clitocybe nebularis* | Clitocybe | E2 | 388 | 0.018 | 3 | 0.000 | 0.000 | 0.001 | 0.000 | 0.000 | 0.006 | 0.002 | 0.000 | 0.000 |
| *Cyclocybe erebia* | Cyclocybe | E1 | 377 | 0.017 | 7 | 0.000 | 0.000 | 0.011 | 0.001 | 0.000 | 0.006 | 0.002 | 0.000 | 0.000 |
| *Amanita excelsa* | Amanita | E2 | 350 | 0.016 | 1 | 0.000 | 0.000 | 0.000 | 0.000 | 0.000 | 0.000 | 0.010 | 0.000 | 0.001 |
| *Meripilus giganteus* | Meripilus | E2 | 269 | 0.012 | 2 | 0.000 | 0.000 | 0.000 | 0.000 | 0.000 | 0.000 | 0.005 | 0.000 | 0.000 |
| *Fomes fomentarius* | Fomes | E1 | 267 | 0.012 | 2 | 0.000 | 0.000 | 0.000 | 0.000 | 0.000 | 0.000 | 0.000 | 0.000 | 0.020 |
| *Russula odorata* | Russula | E1 | 254 | 0.012 | 5 | 0.000 | 0.000 | 0.000 | 0.000 | 0.000 | 0.000 | 0.005 | 0.000 | 0.000 |
| *Laccaria amethystina* | Laccaria | E1 | 224 | 0.010 | 2 | 0.000 | 0.000 | 0.026 | 0.000 | 0.001 | 0.000 | 0.001 | 0.000 | 0.000 |
| *Lycoperdon ericaeum* | Lycoperdon | E1 | 220 | 0.010 | 2 | 0.000 | 0.000 | 0.000 | 0.011 | 0.010 | 0.000 | 0.001 | 0.000 | 0.000 |
| *Lactarius circellatus* | Lactarius | E1 | 214 | 0.010 | 3 | 0.000 | 0.023 | 0.000 | 0.003 | 0.000 | 0.000 | 0.000 | 0.000 | 0.000 |
| *Lepiota magnispora* | Lepiota | E1 | 184 | 0.009 | 1 | 0.000 | 0.000 | 0.000 | 0.000 | 0.000 | 0.000 | 0.002 | 0.000 | 0.000 |

| Species | Genus | FES | Total reads | % pool | n ASV | Field | 22 | 85 | 150 | 200 | 600 | 1600 | 2100 | 10000 |
|---|---|---|---|---|---|---|---|---|---|---|---|---|---|---|
| *Laccaria laccata* | Laccaria | E1 | 182 | 0.008 | 1 | 0.000 | 0.000 | 0.000 | 0.000 | 0.000 | 0.000 | 0.000 | 0.000 | 0.010 |
| *Infundibulicybe gibba* | Infundibulicybe | E2 | 176 | 0.008 | 1 | 0.000 | 0.000 | 0.000 | 0.000 | 0.000 | 0.003 | 0.000 | 0.000 | 0.000 |
| *Calocera viscosa* | Calocera | E1 | 166 | 0.008 | 2 | 0.018 | 0.000 | 0.004 | 0.000 | 0.000 | 0.000 | 0.000 | 0.000 | 0.000 |
| *Russula farinipes* | Russula | E1 | 135 | 0.006 | 3 | 0.000 | 0.004 | 0.000 | 0.002 | 0.000 | 0.000 | 0.001 | 0.000 | 0.000 |
| *Coprinellus radians* | Coprinellus | E1 | 133 | 0.006 | 4 | 0.000 | 0.000 | 0.000 | 0.000 | 0.006 | 0.001 | 0.000 | 0.000 | 0.001 |
| *Rhodocollybia butyracea* | Rhodocollybia | E1 | 102 | 0.005 | 2 | 0.000 | 0.000 | 0.000 | 0.000 | 0.000 | 0.002 | 0.001 | 0.000 | 0.000 |
| *Kuehneromyces mutabilis* | Kuehneromyces | E1 | 100 | 0.005 | 2 | 0.000 | 0.000 | 0.000 | 0.003 | 0.000 | 0.000 | 0.001 | 0.000 | 0.000 |
| *Peziza badia* | Peziza | E1 | 99 | 0.005 | 1 | 0.000 | 0.000 | 0.009 | 0.000 | 0.000 | 0.000 | 0.000 | 0.002 | 0.000 |
| *Ustilago maydis* | Ustilago | E1 | 86 | 0.004 | 1 | 0.005 | 0.001 | 0.000 | 0.000 | 0.000 | 0.000 | 0.001 | 0.000 | 0.000 |
| *Tremella mesenterica* | Tremella | E2 | 74 | 0.003 | 4 | 0.000 | 0.003 | 0.000 | 0.000 | 0.002 | 0.000 | 0.001 | 0.000 | 0.000 |
| *Daedaleopsis confragosa* | Daedaleopsis | E1 | 64 | 0.003 | 2 | 0.008 | 0.000 | 0.000 | 0.000 | 0.000 | 0.000 | 0.002 | 0.000 | 0.000 |
| *Melanogaster ambiguus* | Melanogaster | E1 | 63 | 0.003 | 2 | 0.000 | 0.000 | 0.000 | 0.000 | 0.000 | 0.000 | 0.000 | 0.005 | 0.000 |
| *Lactarius blennius* | Lactarius | E1 | 60 | 0.003 | 1 | 0.000 | 0.000 | 0.000 | 0.000 | 0.006 | 0.000 | 0.000 | 0.000 | 0.000 |
| *Aleuria aurantia* | Aleuria | E2 | 59 | 0.003 | 2 | 0.000 | 0.000 | 0.000 | 0.000 | 0.000 | 0.000 | 0.000 | 0.000 | 0.003 |
| *Mycena pura* | Mycena | E2 | 54 | 0.002 | 4 | 0.000 | 0.000 | 0.000 | 0.000 | 0.001 | 0.000 | 0.000 | 0.000 | 0.001 |
| *Cortinarius anomalus* | Cortinarius | E1 | 49 | 0.002 | 2 | 0.000 | 0.000 | 0.000 | 0.001 | 0.000 | 0.001 | 0.000 | 0.000 | 0.000 |
| *Coprinellus disseminatus* | Coprinellus | E2 | 44 | 0.002 | 2 | 0.000 | 0.001 | 0.000 | 0.001 | 0.000 | 0.000 | 0.000 | 0.000 | 0.000 |
| *Lepista nuda* | Lepista | E2 | 43 | 0.002 | 2 | 0.000 | 0.000 | 0.000 | 0.000 | 0.000 | 0.001 | 0.000 | 0.000 | 0.000 |
| *Cortinarius cinnamomeus* | Cortinarius | E2 | 38 | 0.002 | 1 | 0.000 | 0.000 | 0.000 | 0.002 | 0.000 | 0.000 | 0.000 | 0.000 | 0.000 |
| *Stropharia caerulea* | Stropharia | E1 | 37 | 0.002 | 2 | 0.000 | 0.003 | 0.000 | 0.000 | 0.000 | 0.000 | 0.000 | 0.000 | 0.000 |
| *Mycetinis alliaceus* | Mycetinis | E1 | 35 | 0.002 | 1 | 0.000 | 0.000 | 0.000 | 0.000 | 0.000 | 0.000 | 0.001 | 0.000 | 0.000 |
| *Boletus edulis* | Boletus | E1 | 34 | 0.002 | 2 | 0.000 | 0.000 | 0.000 | 0.000 | 0.000 | 0.000 | 0.001 | 0.000 | 0.000 |
| *Pluteus cervinus* | Pluteus | E1 | 29 | 0.001 | 2 | 0.000 | 0.000 | 0.000 | 0.000 | 0.000 | 0.000 | 0.000 | 0.000 | 0.000 |
| *Homophron spadiceum* | Homophron | E1 | 27 | 0.001 | 2 | 0.000 | 0.000 | 0.000 | 0.000 | 0.000 | 0.001 | 0.000 | 0.000 | 0.000 |
| *Lentinellus cochleatus* | Lentinellus | E1 | 27 | 0.001 | 3 | 0.000 | 0.000 | 0.001 | 0.000 | 0.001 | 0.000 | 0.000 | 0.000 | 0.000 |
| *Lentinus tigrinus* | Lentinus | E1 | 26 | 0.001 | 1 | 0.000 | 0.000 | 0.000 | 0.000 | 0.000 | 0.000 | 0.000 | 0.000 | 0.002 |
| *Coprinopsis acuminata* | Coprinopsis | E2 | 25 | 0.001 | 1 | 0.000 | 0.000 | 0.000 | 0.000 | 0.000 | 0.000 | 0.000 | 0.000 | 0.000 |
| *Russula vesca* | Russula | E1 | 25 | 0.001 | 1 | 0.000 | 0.000 | 0.000 | 0.000 | 0.000 | 0.000 | 0.000 | 0.000 | 0.001 |
| *Agaricus arvensis* | Agaricus | E2 | 23 | 0.001 | 2 | 0.000 | 0.000 | 0.000 | 0.000 | 0.000 | 0.000 | 0.000 | 0.000 | 0.000 |
| *Tricholoma populinum* | Tricholoma | E2 | 21 | 0.001 | 2 | 0.000 | 0.000 | 0.003 | 0.000 | 0.000 | 0.000 | 0.000 | 0.000 | 0.000 |
| *Coprinopsis radiata* | Coprinopsis | E1 | 20 | 0.001 | 2 | 0.000 | 0.000 | 0.000 | 0.000 | 0.000 | 0.000 | 0.000 | 0.000 | 0.000 |
| *Laccaria tortilis* | Laccaria | E1 | 20 | 0.001 | 6 | 0.000 | 0.000 | 0.000 | 0.000 | 0.000 | 0.000 | 0.000 | 0.000 | 0.000 |
| *Russula pseudointegra* | Russula | E1 | 20 | 0.001 | 1 | 0.000 | 0.000 | 0.000 | 0.001 | 0.000 | 0.000 | 0.000 | 0.000 | 0.000 |
| *Russula melliolens* | Russula | E1 | 17 | 0.001 | 1 | 0.000 | 0.000 | 0.000 | 0.000 | 0.000 | 0.000 | 0.000 | 0.000 | 0.000 |
| *Crepidotus luteolus* | Crepidotus | E1 | 13 | 0.001 | 1 | 0.000 | 0.000 | 0.000 | 0.000 | 0.000 | 0.000 | 0.000 | 0.000 | 0.000 |
| *Cerioporus squamosus* | Cerioporus | E2 | 12 | 0.001 | 1 | 0.000 | 0.000 | 0.001 | 0.000 | 0.000 | 0.000 | 0.000 | 0.000 | 0.000 |
| *Clathrus archeri* | Clathrus | E2 | 12 | 0.001 | 1 | 0.000 | 0.000 | 0.000 | 0.000 | 0.000 | 0.000 | 0.000 | 0.000 | 0.000 |
| *Laccaria pumila* | Laccaria | E1 | 12 | 0.001 | 2 | 0.000 | 0.000 | 0.001 | 0.000 | 0.000 | 0.000 | 0.000 | 0.000 | 0.000 |
| *Lycoperdon nigrescens* | Lycoperdon | E2 | 10 | 0.000 | 3 | 0.000 | 0.000 | 0.000 | 0.000 | 0.000 | 0.000 | 0.000 | 0.000 | 0.000 |
| *Pholiota squarrosa* | Pholiota | E2 | 10 | 0.000 | 1 | 0.000 | 0.000 | 0.000 | 0.000 | 0.000 | 0.000 | 0.000 | 0.000 | 0.000 |
| *Clavulinopsis helvola* | Clavulinopsis | E1 | 9 | 0.000 | 1 | 0.000 | 0.000 | 0.001 | 0.000 | 0.000 | 0.000 | 0.000 | 0.000 | 0.000 |
| *Phaeotremella foliacea* | Phaeotremella | E1 | 9 | 0.000 | 1 | 0.000 | 0.000 | 0.000 | 0.000 | 0.000 | 0.000 | 0.000 | 0.000 | 0.000 |
| *Amanita crocea* | Amanita | E2 | 8 | 0.000 | 1 | 0.000 | 0.000 | 0.000 | 0.000 | 0.000 | 0.000 | 0.000 | 0.000 | 0.000 |
| *Lyophyllum decastes* | Lyophyllum | E1 | 8 | 0.000 | 2 | 0.000 | 0.000 | 0.000 | 0.000 | 0.000 | 0.000 | 0.000 | 0.000 | 0.000 |
| *Thelephora anthocephala* | Thelephora | E1 | 8 | 0.000 | 1 | 0.000 | 0.001 | 0.000 | 0.000 | 0.000 | 0.000 | 0.000 | 0.000 | 0.000 |
| *Pseudoclitocybe cyathiformis* | Pseudoclitocybe | E1 | 7 | 0.000 | 1 | 0.000 | 0.000 | 0.000 | 0.000 | 0.000 | 0.000 | 0.000 | 0.000 | 0.000 |
| *Tricholoma scalpturatum* | Tricholoma | E1 | 7 | 0.000 | 1 | 0.000 | 0.000 | 0.001 | 0.000 | 0.000 | 0.000 | 0.000 | 0.000 | 0.000 |
| *Amanita pachycolea* | Amanita | E1 | 6 | 0.000 | 1 | 0.000 | 0.000 | 0.000 | 0.000 | 0.000 | 0.000 | 0.000 | 0.000 | 0.000 |
| *Morchella semilibera* | Morchella | E2 | 6 | 0.000 | 1 | 0.000 | 0.000 | 0.001 | 0.000 | 0.000 | 0.000 | 0.000 | 0.000 | 0.000 |
| *Pholiota adiposa* | Pholiota | E1 | 6 | 0.000 | 2 | 0.000 | 0.000 | 0.000 | 0.000 | 0.000 | 0.000 | 0.000 | 0.000 | 0.000 |
| *Pluteus salicinus* | Pluteus | E1 | 6 | 0.000 | 1 | 0.000 | 0.000 | 0.001 | 0.000 | 0.000 | 0.000 | 0.000 | 0.000 | 0.000 |
| *Schizophyllum commune* | Schizophyllum | E1 | 6 | 0.000 | 1 | 0.000 | 0.000 | 0.000 | 0.000 | 0.000 | 0.000 | 0.000 | 0.000 | 0.000 |
| *Agaricus abruptibulbus* | Agaricus | E2 | 5 | 0.000 | 2 | 0.000 | 0.000 | 0.000 | 0.000 | 0.000 | 0.000 | 0.000 | 0.000 | 0.000 |
| *Coprinus comatus* | Coprinus | E1 | 5 | 0.000 | 1 | 0.000 | 0.000 | 0.000 | 0.000 | 0.000 | 0.000 | 0.000 | 0.000 | 0.000 |
| *Hericium coralloides* | Hericium | E2 | 5 | 0.000 | 1 | 0.000 | 0.000 | 0.000 | 0.000 | 0.000 | 0.000 | 0.000 | 0.000 | 0.000 |
| *Ripartites tricholoma* | Ripartites | E1 | 5 | 0.000 | 1 | 0.000 | 0.000 | 0.000 | 0.000 | 0.000 | 0.000 | 0.000 | 0.000 | 0.000 |
| *Agrocybe praecox* | Agrocybe | E1 | 4 | 0.000 | 1 | 0.000 | 0.000 | 0.000 | 0.000 | 0.000 | 0.000 | 0.000 | 0.000 | 0.000 |
| *Choiromyces meandriformis* | Choiromyces | E2 | 4 | 0.000 | 1 | 0.000 | 0.000 | 0.000 | 0.000 | 0.000 | 0.000 | 0.000 | 0.000 | 0.000 |

| Species | Genus | FES | Total reads | % pool | n ASV | Field | 22 | 85 | 150 | 200 | 600 | 1600 | 2100 | 10000 |
|---|---|---|---|---|---|---|---|---|---|---|---|---|---|---|
| *Plicaturopsis crispa* | Plicaturopsis | E1 | 4 | 0.000 | 1 | 0.002 | 0.000 | 0.000 | 0.000 | 0.000 | 0.000 | 0.000 | 0.000 | 0.000 |
| *Russula heterophylla* | Russula | E1 | 4 | 0.000 | 1 | 0.000 | 0.000 | 0.000 | 0.000 | 0.000 | 0.000 | 0.000 | 0.000 | 0.000 |
| *Tricholoma ustale* | Tricholoma | E2 | 4 | 0.000 | 1 | 0.000 | 0.000 | 0.000 | 0.000 | 0.000 | 0.000 | 0.000 | 0.000 | 0.000 |
| *Auricularia americana* | Auricularia | E1 | 3 | 0.000 | 1 | 0.000 | 0.000 | 0.000 | 0.000 | 0.000 | 0.000 | 0.000 | 0.000 | 0.000 |
| *Hebeloma mesophaeum* | Hebeloma | E2 | 3 | 0.000 | 1 | 0.000 | 0.000 | 0.000 | 0.000 | 0.000 | 0.000 | 0.000 | 0.000 | 0.000 |
| *Xylaria polymorpha* | Xylaria | E1 | 3 | 0.000 | 1 | 0.000 | 0.000 | 0.000 | 0.000 | 0.000 | 0.000 | 0.000 | 0.000 | 0.000 |
| *Calvatia gigantea* | Calvatia | E2 | 2 | 0.000 | 1 | 0.000 | 0.000 | 0.000 | 0.000 | 0.000 | 0.000 | 0.000 | 0.000 | 0.000 |
| *Coprinopsis atramentaria* | Coprinopsis | E2 | 2 | 0.000 | 1 | 0.000 | 0.000 | 0.000 | 0.000 | 0.000 | 0.000 | 0.000 | 0.000 | 0.000 |
| *Lactarius pubescens* | Lactarius | E1 | 2 | 0.000 | 1 | 0.000 | 0.000 | 0.000 | 0.000 | 0.000 | 0.000 | 0.000 | 0.000 | 0.000 |
| *Rhodocollybia maculata* | Rhodocollybia | E1 | 2 | 0.000 | 1 | 0.000 | 0.000 | 0.000 | 0.000 | 0.000 | 0.000 | 0.000 | 0.000 | 0.000 |
| *Suillus collinitus* | Suillus | E1 | 2 | 0.000 | 1 | 0.000 | 0.000 | 0.000 | 0.000 | 0.000 | 0.000 | 0.000 | 0.000 | 0.000 |
